# Structural and compositional organization of the conserved tardigrade dark proteome

**DOI:** 10.64898/2026.12.14.773776

**Authors:** Pavel Barahtjan, Kazuharu Arakawa, Giovanni D’Angelo

## Abstract

In *Hypsibius exemplaris* and *Ramazzottius varieornatus*, 33% and 43% of proteins lack an InterPro cross-reference in UniProtKB, the operationally defined “dark” proteome. Known stress effectors like CAHS and Dsup fall within this group, but most remain uncharacterized. Here, we complement sequence homology with structural and compositional analyses to ask what these proteins are. From the *H. exemplaris* proteome and public AlphaFold models, we define a conserved dark core of 1,898 proteins and divide it into two operational groups, lower-disorder and higher-disorder. Within the lower-disorder group, a family-balanced ranked shortlist of 39 high-confidence models carries candidate lipid-pocket-like motifs; these candidates are enriched in predicted transmembrane helices but not over-represented among stress-induced genes. The higher-disorder group contains the known CAHS effectors and is preferentially induced under desiccation and in the 500 Gy/exposure-duration condition. The conserved tardigrade dark core thus appears heterogeneous, with two operational groups that differ in composition and predicted structure.

## Introduction

Tardigrades are microscopic invertebrates that survive desiccation and freezing through reversible ametabolic states and can also tolerate ionizing radiation and vacuum^1,2^. The molecular basis of this tolerance is only partly understood, as much of it rests on evolutionarily unique proteins. The cytoplasmic-abundant heat-soluble (CAHS) proteins form reversible fibrous and gel-like assemblies during dehydration^3–5^ while the secretory-abundant heat-soluble (SAHS) proteins adopt a fatty acid binding protein fold with putative lipid-binding cavities^3,6^. Furthermore, the damage-suppressor protein Dsup physically shields DNA from radiation-induced breakage^7,8^. These proteins are primarily tardigrade-specific, and are models for anhydrobiotic stress tolerance^9^. Recently, storage cells of *Ramazzottius varieornatus* were shown to maintain stable protein levels through desiccation, with a dense cytoplasm in which most ribosomes already hibernate before water loss^10^.

Across well-assembled tardigrade genomes, roughly 40% of predicted proteins carry no interpretable domain annotation at all, meaning no assignable InterPro domain signature^11^. In the recently published *Hypsibius henanensis* genome, ∼30% of 14,701 genes are tardigrade-unique^12^ and the same pattern is also present in *R. varieornatus*^7^ and *Hypsibius exemplaris*^11^. By analogy with the dark matter of cosmology, the term “dark proteome” describes these proteins^13^. Many are transcribed and conserved across tardigrade species, yet lack domain-based functional annotation. Here, we use a strict, operational definition of “dark”: a protein that lacks an InterPro^14^ cross-reference in UniProtKB. This definition differs from taxonomic restriction, because a lineage-specific protein with a recognizable domain is not dark here, and from whether a protein has been studied. For example, CAHS proteins lack an InterPro cross-reference and are dark by this definition.

A dark proteome is not exclusive to tardigrades, as homology-based function assignment leaves one in every sequenced lineage, from human to microbe^13^. Tardigrades are especially informative to study the potential functions of dark proteomes, as here the dark fraction demonstrably contains proteins implicated in stress resistance, and the uncharacterized majority may contain similar effectors. Recent developments in bioinformatics provide a toolkit that allows us to study the dark proteome in more depth. First, accurate structure prediction^15^ enables a three-dimensional model for essentially every dark protein^16^, and structure is conserved three to ten times deeper than sequence^17^. A fold, or even a local functional-site geometry, can indicate a function that is not apparent from the sequence. Fast structural search^18^, structure-scale clustering^19^, and discontinuous structural-motif search^20^ turn this into a scalable annotation strategy. Protein language models embed sequences in a space where functional neighbours cluster even without alignable similarity^21,22^ and, unlike structure, also reach intrinsically disordered proteins.

Part of this toolkit was previously applied to tardigrades: FANTASIA, a protein language model pipeline, transferred Gene Ontology annotations across roughly 1,000 animal proteomes and reported phylum-level functional enrichment for tardigrades^23^. That approach assigns broad functional labels from embedding similarity, whereas here we characterize structural organization, intrinsic disorder, evolutionary conservation, lipid-pocket-like motifs and stress expression within the conserved tardigrade dark core. Furthermore, a recent preprint used language model embeddings to build a functional atlas of the tardigrade “resistome,” recovering guardian and vitrification candidates^24^.

Here, we set out to provide a structural census, a systematic test of whether tardigrade dark proteins carry recognizable structural folds and recognizable functional-site geometries. We focused the functional-site half of that census on lipid binding pockets for two reasons. First, lipid handling is a large but structurally unifiable target. Lipids are poorly water-soluble, so cells rely on a mechanistically diverse set of proteins to handle them, such as intracellular lipid binding proteins, lipid transfer domains, nuclear receptor ligand binding domains, phosphoinositide recognition modules and lipid metabolizing enzymes. Although these proteins adopt unrelated folds, each solves the same physical problem of enclosing a hydrophobic ligand in a complementary cavity, so a single curated motif set can probe many of these families. Second, lipid binding is a possible mode of tardigrade stress protection, given the putative lipid-binding cavities of the SAHS proteins^3,6^, although a direct stress-protective role for that binding has not yet been established.

We report that census for the conserved core of the *H. exemplaris* dark proteome. We found that the dark core is not one class of proteins but can be divided into two operational groups that differ in composition and in stress-induction frequency. The lower-disorder group includes a shortlist of candidates with lipid-pocket-like motifs, whereas the higher-disorder group is polyampholyte-rich and contains CAHS proteins.

## Results

### The dark proteome is large, conserved and more divergent

We defined the dark set operationally as proteins without an InterPro cross-reference in UniProtKB. This operational criterion is independent of whether a protein has been studied. Applying this criterion to the *H. exemplaris* reference proteome (20,832 proteins) yielded 6,885 dark proteins (33.1%; **Fig. 1** and **Supplementary Figure 1**), and the same criterion leaves 9,918 of the 22,940 *R. varieornatus* proteins (43.2%) dark. Comparison with four other tardigrade species, from the congener *H. henanensis* to the heterotardigrade *Echiniscus testudo*^25^, assigned each dark protein to the deepest tier at which a homolog was detected (**Fig. 1a**). Most dark proteins are shared beyond *H. exemplaris*. In total, 4,504 (65.4%) have a homolog in at least one other species, 406 of them in *E. testudo*, while 2,381 are *H. exemplaris*-only. Requiring at least 50% alignment coverage (**Supplementary Note 1**) lowers the number with a homolog in another species to 3,051 (44.3%).

**Fig. 1.**
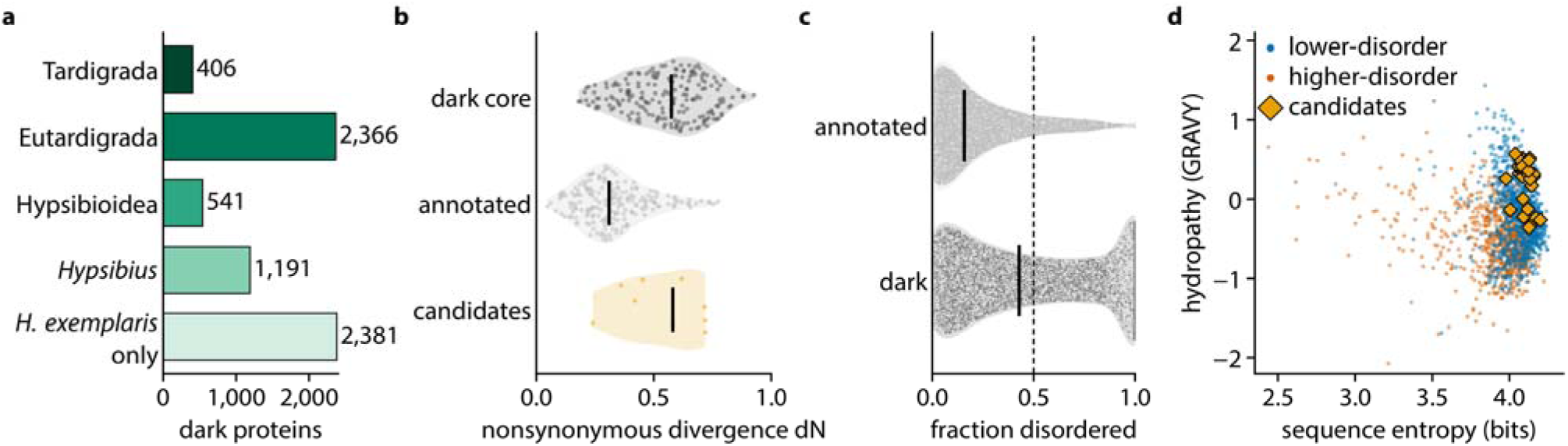
The tardigrade dark proteome is a large, conserved set with two disorder-defined groups. a, Conservation tiers of dark genes, from Tardigrada-deep (homolog in the heterotardigrade *E. testudo*) to *H. exemplaris*-only. *E. testudo* homologs come from a translated search of its gene-model regions. b, Nonsynonymous divergence dN on genome-wide, unique strict reciprocal-best-hit (RBH) orthology proxies between *H. exemplaris* and *R. varieornatus*. The groups are 200 conserved-dark-core pairs, 200 annotated control pairs and the 9 candidates with a unique strict RBH pair. Median dN 0.575 versus 0.310 (two-sided Mann-Whitney p = 5.9×10^−31^, length-controlled p = 6.6×10^−27^, Cliff’s δ = 0.67). Because synonymous divergence (dS) is saturated, dN is shown as relative pairwise divergence only. c, Per-residue disorder (metapredict) of the dark set and of annotated proteins. Lines, medians. d, Sequence entropy and hydropathy of the two groups of the conserved dark core, split at a predicted disordered fraction of 0.5. The lower-disorder group (1,133 proteins) holds all 39 candidates. The higher-disorder group (765 proteins) is shifted to lower entropy and hydropathy.

Next, we assessed pairwise sequence divergence among conserved dark-core genes. We estimated nonsynonymous divergence (dN) on genome-wide, unique strict reciprocal-best-hit (RBH) orthology proxies between *H. exemplaris* and *R. varieornatus.* For the 200 conserved-dark-core pairs and 200 annotated (InterPro-positive) control pairs, synonymous divergence (dS) is saturated. The Jukes-Cantor correction gives no finite dS for 145 dark-core and 167 annotated pairs (**Supplementary Figure 1a**). A dN/dS ratio is therefore unreliable, and we report only relative pairwise divergence, which does not support an inference about selection, constraint relative to neutrality or gene authenticity. The conserved dark core shows higher estimated pairwise nonsynonymous divergence than the sampled annotated controls (median dN 0.575 versus 0.310; **Fig. 1b**). This difference is partly confounded by sequence identity: dark-core pairs are less similar (median 40% versus 62% identity). Within the 30 to 40% identity bin the groups are indistinguishable (p = 0.91), while dark-core dN stays higher at 40 to 70% identity.

Independent proteomic evidence indicates that part of the conserved dark core is translated. In a published *H. exemplaris* proteome acquired for an unrelated purpose (PRIDE PXD047724)^26^, 410 dark proteins were identified by at least one peptide and 226 by two or more. These include 267 and 167, respectively, of the 1,898-protein conserved dark core (**Supplementary Figure 1b**). This experiment detected only 14.3% of the proteome overall and left 80.3% of annotated proteins unobserved, so non-detection is not evidence of absence. Detection increased monotonically with conservation depth, from 0.17% of *H. exemplaris*-only dark proteins to 11.4% of Tardigrada-deep ones (two-peptide criterion; **Supplementary Figure 1c**). This gradient persisted after controlling for the number of uniquely identifying tryptic peptides, protein length and disorder. Against annotated proteins matched on that same mappability, the conserved dark core was detected at 8.90% versus 16.41% (odds ratio 0.50).

### The dark core divides into two compositional groups

Next, we asked what the dark proteome is composed of. A per-residue disorder census, obtained with metapredict^27^, shows that the dark proteome is far more disordered than the annotated proteome (mean disordered fraction 0.49 versus 0.23), and that 45.7% of dark proteins are at least 50% disordered (**Fig. 1c**, **Supplementary Figure 1d,e**). Moreover, proteins without an InterPro cross-reference are more disordered than annotated proteins in all eight other ecdysozoan reference proteomes analysed with the same pipeline, by a similar margin (dark minus annotated mean disordered fraction 0.21 to 0.37 across the ten proteomes). The two tardigrades rank 8 and 4 of 10 (*H. exemplaris* 0.26 and *R. varieornatus* 0.29), and 8 and 5 of 10 after adjustment for length. This suggests that the excess disorder is a general property of InterPro-negative proteins rather than a tardigrade trait (**Supplementary Figure 1f,g**).

An unbiased 28-feature compositional scan of the whole conserved dark core against the annotated proteome shows that the dark set is not compositionally homogeneous. The single strongest separator of the conserved dark core from annotated proteins is low sequence entropy, a low-complexity signature. Therefore, the core was split on predicted disorder fraction into a lower-disorder group (1,133 proteins) that holds all 39 candidates described below, and a higher-disorder group (765 proteins, 40% of the core; **Fig. 1d**). The single threshold at 0.5 lies at the boundary between the two components of a Gaussian mixture fitted to the disordered fraction (Methods). This share is not unusual: core analogues defined in the same way hold 42% higher-disorder proteins in a nematode pair and 76% in a dipteran pair (**Supplementary Figure 1h**). The higher-disorder group is serine- and proline-rich, low-complexity, and shares compositional features with the CAHS anhydrobiosis proteins. Against annotated proteins matched on both length and the fraction of disorder-promoting residues, the conserved dark core remains depleted of charged residues (mostly Lys and Glu) and enriched in Thr and Ser (Methods). This indicates that the composition of the conserved dark core is not explained by length and disorder-promoting composition alone.

Because the two groups differ in how much stable structure they are predicted to have, we characterized the lower-disorder group by structure and structural motifs, and the higher-disorder group by charge patterning and composition.

### Lipid-pocket-like motifs in the lower-disorder group

For the lower-disorder conserved dark core, AlphaFold DB models were retrieved and a two-stage structural census was run on its 381 high-confidence models (mean predicted local distance difference test score, pLDDT, ≥ 70). A global Foldseek search against the PDB and Swiss-Prot AlphaFold databases finds a confident structural match for 148 of the 381 models (38.8%) and leaves 233 (61.2%) without one, among them 19 recurrent clusters (**Fig. 2a**). Thus, most high-confidence lower-disorder models have no confident structural match in current databases.

**Fig. 2.**
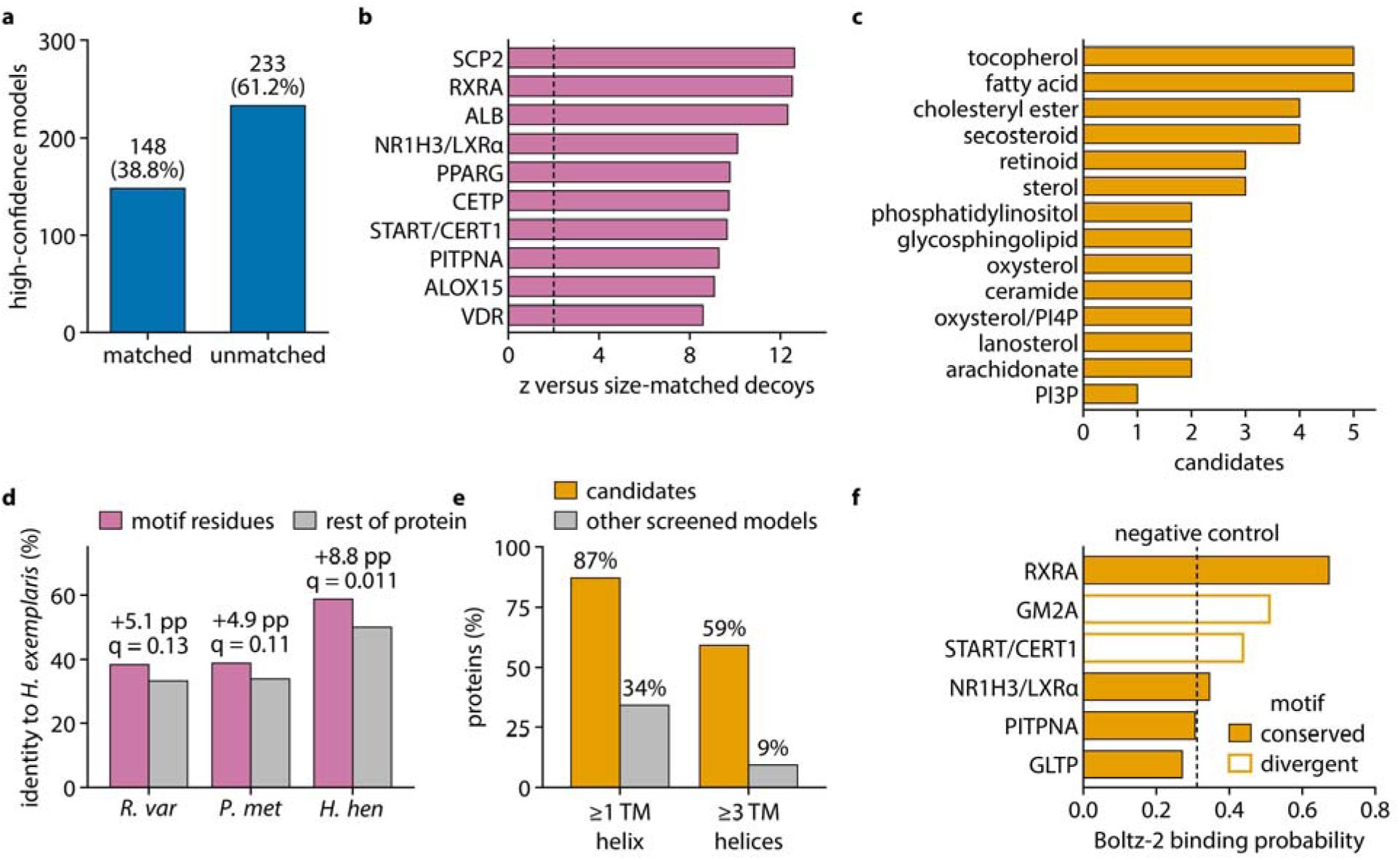
A family-level structural screen finds lipid-pocket-like motifs in dark proteins. a, Structural census of the 381 high-confidence models (mean pLDDT ≥ 70) of the lower-disorder group. Matched (148), at least one Foldseek hit with query-normalized TM-score ≥ 0.5 and probability ≥ 0.9; unmatched (233), none. b, The ten highest-scoring of the 22 atlas lipid-pocket motifs recovered in the dark set above a size-matched decoy null. The z-score is against 1,000 decoy constellations; all 22 have BH q < 0.05. c, Representative atlas lipid-class labels of the 39 candidates (14 labels, none with more than five candidates). The labels reflect the family-balanced selection rule. d, Cross-species pocket-residue conservation. Motif-residue versus rest-of-protein identity to *H. exemplaris*, averaged within each one-way best-hit target (21, 19 and 33 targets). Mean difference: *R. varieornatus* +5.1 percentage points (pp), BH q = 0.13; *P. metropolitanus* +4.9 pp, q = 0.11; *H. henanensis* +8.8 pp, q = 0.011. e, Predicted transmembrane topology of the 39 candidates and of the 342 other screened high-confidence models. At least one predicted transmembrane helix, 87% versus 34%; at least three, 59% versus 9% (two-sided Fisher exact test, odds ratio 13.1 and 13.9, p = 1.4×10^−10^ and 3.6×10^-12^). Five candidates are predicted soluble. f, Boltz-2 binding probability for six candidates co-folded with their matched lipids. Dashed line, negative control (the RXRA candidate with a mismatched phosphatidylinositol ligand). Filled bars, motifs of the conserved class, which find all or most human members of their atlas family; open bars, the two motifs of the divergent class, which find only their reference protein (Methods). Full family-level results for panel b are provided in **Supplementary Table 1**. Panel d controls are shown in **Supplementary Figure 4**.

To further differentiate the proteins, we performed a functional-site analysis. The dark set was scanned with a curated atlas of 27 lipid-binding-pocket motifs covering diverse lipid-handling protein families (**Supplementary Table 1**). Each motif is a discontinuous residue constellation defined from one ligand-bound (holo) reference structure, mapped onto the AlphaFold model of the reference protein and searched with Folddisco^20^. Against size-matched random residue constellations drawn from the same structures, 22 of the 27 motifs are recovered in dark proteins above the decoy expectation (z = 2.3 to 12.6, Benjamini-Hochberg (BH) q < 0.05; **Fig. 2b** shows the ten highest-scoring motifs). The family names are best-matching atlas labels, not ligand assignments. The largest enrichments were observed for the SCP2 sterol-carrier, RXR retinoid-receptor, albumin fatty-acid and LXRα oxysterol-receptor pockets. The GM2-ganglioside activator and the ceramide-transfer START domain were also strongly recovered (**Fig. 2b**; **Supplementary Table 1**).

For prioritization, we retained the five highest-scoring above-threshold hits per recovered family, required mean model confidence pLDDT ≥ 70 and de-duplicated proteins across families. This yielded a family-balanced ranked shortlist of 39 dark proteins with a lipid-pocket-like motif (**Fig. 2c**; **Supplementary Table 2**). We refer to these proteins as candidates throughout; the term does not imply an established transport or lipid-binding function. The representative atlas motifs of these proteins span sterol, fatty acid, tocopherol, secosteroid, sphingolipid, phosphoinositide and retinoid binding families (**Supplementary Figure 2a**). The AlphaFold models of the candidates have mean pLDDT values of 70.6 to 90.0 (median 80.0; **Supplementary Figure 2b**). The complementary lower-disorder structural and topology census is shown in **Supplementary Figure 3a,b**.

Twelve of the 39 were retained through more than one atlas family, and in the full screen 37 of the 39 match more than one recovered family. Therefore, the assigned lipid class is the best-scoring match among retained hits rather than a unique assignment. Family-level significance is controlled for the false discovery rate (FDR) across the 27 motif families. However, the per-protein calls use a fixed decoy-ceiling threshold whose null is size-matched only (**Supplementary Note 1**). Without the per-family cap, 190 of the 381 screened high-confidence models pass at least one recovered family threshold, a lower bound because RXRA reaches the stored-match limit (**Supplementary Data 1**).

Two exploratory lines of evidence, plus a prioritized subset, accompany these calls. Aligned motif residues tend to be more conserved than the rest of the same protein, although significantly so only in *H. henanensis*. After averaging within one-way best-hit targets and correcting across species, the mean difference is positive in all three species (+4.9 to +8.8 percentage points; **Fig. 2d**; **Supplementary Figure 4a**). A fourteen-candidate subset shows above-background motif-residue identity in every species in which an ortholog was recovered (*R. varieornatus*, *Paramacrobiotus metropolitanus* and *H. henanensis*; **Supplementary Figure 4b**). We present this subset as an all-positive best-hit prioritization rather than an independent validation, because it is defined by the same signal it reports and its cross-species mappings are one-way best-hit mappings. The subset includes CYP51, SCP2, CETP, START/CERT1, tocopherol-transfer, vitamin-D-receptor, RXR and LXRα motifs.

Next, we asked whether the motif region is conserved at the structural level. We folded the 51 distinct *P. metropolitanus* and *H. henanensis* best-hit orthologs with Boltz-2 (median predicted template modelling score, pTM, 0.77) and superposed each onto its *H. exemplaris* candidate (69 candidate-ortholog pairs). The quantitative analysis was restricted to the 35 reciprocal-best-hit ortholog-proxy pairs spanning 23 *H. exemplaris* proteins. Because the pairs are clustered within these proteins, this analysis is exploratory (Methods). The TM-scores indicate that the fold is broadly conserved (median TM-score 0.78; 30 of 35 pairs at TM-score ≥ 0.5; **Supplementary Figure 4c**). Mapped motif residues lie closer to the superposed ortholog than size-matched non-motif controls (motif-region backbone proximity 0.59 versus 0.31, one value per *H. exemplaris* protein; **Supplementary Figure 4d,e**).

We next asked whether the candidates differ in predicted membrane topology from the 342 other high-confidence models that entered the same motif screen but were not retained by the ranking rule. Of the 39, 34 (87%) have at least one predicted transmembrane helix and 23 (59%) are polytopic (at least three transmembrane helices), versus 34% (117/342) and 9% (32/342) of the other screened models (**Fig. 2e**). The enrichment does not depend on the per-family cap. The 151 threshold-positive models outside the shortlist are also enriched in predicted transmembrane helices relative to the 191 that pass no family threshold (at least one transmembrane helix, 56% versus 17%; at least three, 20% versus 1%; **Supplementary Figure 2c**). Because the enrichment extends across the whole threshold-positive set, it may partly reflect which folds the motif screen can match.

A cavity search with fpocket gives little independent support for the motif pockets. At least half of the motif residues line one or more predicted cavities in 27 of the 39 candidates, but only in one (A0A9X6NC32, GLTP motif) does this fraction exceed the random-residue control by two standard deviations (Methods; **Supplementary Note 1**). Finally, Boltz-2 co-folding of six candidates with their matched lipids places 4 of 6 above the binding probability of a mismatched-lipid negative control (**Fig. 2f**; **Supplementary Figure 5a,b**). However, in 5 of the 6 complexes the lipid contacts none of the motif residues of its family, and in the sixth (PITPNA) 1 of the 19 residues it contacts is a motif residue. The predicted complexes therefore do not place the lipid in the motif pocket (Methods). PITPNA has a specific motif geometry (candidate-level decoy z = 7.5; its family maximum in **Fig. 2b** is 9.3), a motif of the conserved class (Methods) and the highest ligand-interface confidence of the six co-folded candidates (interface predicted TM-score, ipTM, 0.83). The binding probability of PITPNA, however, is slightly below that of the negative control (0.306 versus 0.311). Thus, the candidates are a shortlist within the lower-disorder group that is enriched in predicted transmembrane helices.

### A higher-disorder stress-induced group

The higher-disorder group was characterized by charge patterning with CIDER^28^ and by low-complexity and Q/N-rich window scans. As a group, these proteins are rich in low-complexity sequence, net neutral (mean net charge per residue, NCPR, ≈ 0) and well mixed in charge (low charge-patterning parameter κ), a polyampholyte charge-patterning signature similar to that of CAHS proteins^11^ (**Fig. 3a,b**; **Supplementary Figure 6a**). The similarity is compositional and does not demonstrate a shared gelation mechanism. Clustering divides the group into two classes (k-means; Methods). A dominant polyampholyte class (559 proteins, 73%; median fraction of charged residues, FCR, 0.23) contains all five known CAHS proteins. A glycine- and low-complexity-rich (Gly/LCR) class (206, 27%) more often has Q/N-rich windows and has a composition more consistent with self-association. The polyampholyte class is defined by composition alone and, at 559 proteins, is broad: besides the CAHS proteins, it likely includes many other kinds of protein. Polyampholyte-class proteins are longer than Gly/LCR-class proteins (median 314 versus 217.5 residues; **Supplementary Figure 6b**).

**Fig. 3.**
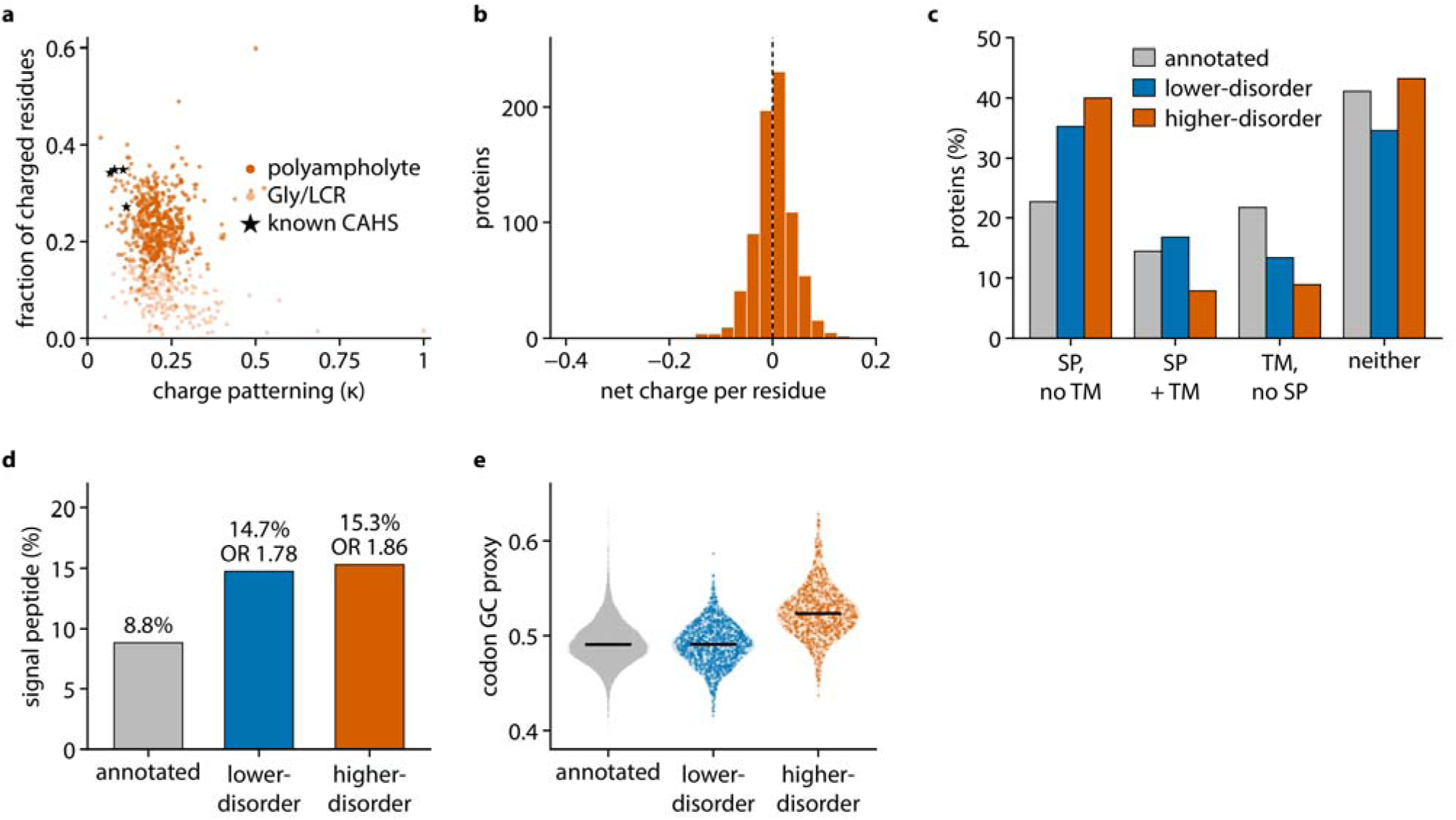
The higher-disorder group is polyampholyte-rich and contains the known CAHS proteins. **a,** In charge-patterning space (κ versus fraction of charged residues) the 765-protein higher-disorder group comprises two compositional k-means classes, a polyampholyte class (559) and a Gly/LCR-rich class (206). The five known CAHS proteins (stars) fall in the polyampholyte class. b, Net charge per residue (median 0.005) and charge-patterning parameter κ (median 0.21) of the group. c, Predicted secretion and topology architecture by group (N-terminal signal-peptide and transmembrane-helix scan). Predicted classical secretion (signal peptide without a transmembrane helix): higher-disorder group 40.0%, lower-disorder group 35.2%, annotated proteins 22.7%. d, Signal peptides called by a stricter von Heijne-type rule score. Called in 15.3% of the higher-disorder and 14.7% of the lower-disorder group versus 8.8% of annotated proteins (two-sided Fisher odds ratios 1.86 and 1.78, p = 2×10^-8^ and 7×10^−10^; higher- against lower-disorder group, p = 0.74). e, Codon GC proxy (expected coding GC from amino-acid composition). Median 0.524 in the higher-disorder group versus 0.490 in annotated proteins (Mann-Whitney p = 2×10^-221^). The lower-disorder group does not differ (0.491, p = 0.45).

Next, we tested how the predicted biophysical properties of the two disorder-defined groups differ (**Supplementary Figure 6c–f**). Relative to the lower-disorder group (and controlled for length by rank-ANCOVA), the higher-disorder group occupies a marginally more expanded polymer regime (ALBATROSS scaling exponent ν 0.53 versus 0.52)^29^. The higher-disorder group shows no enrichment in the catGRANULE 2.0 liquid-liquid phase-separation score (median 0.475 versus 0.480 in the lower-disorder group)^30^. This predictor scores all five CAHS proteins at 0.43 to 0.47, below the median of the higher-disorder group, so the lack of enrichment is not evidence against condensation. However, the higher-disorder group is strongly enriched for π-π contact propensity (PScore)^31^ and for Q/N-rich sequence windows, scored identically in both groups (5.4% of the higher-disorder group versus 0.0% of the lower-disorder group)^32^.

The two classes of the higher-disorder group also differ along these axes. The polyampholyte class is the more expanded and less self-associating class (ν 0.53; 18% net-attractive by the FINCHES homotypic interaction parameter ε^33^; 1.4% with a Q/N-rich window). By contrast, the Gly/LCR class is compositionally more consistent with self-association (16.0% with a Q/N-rich window; median PScore 0.33; 51% net-attractive; **Supplementary Figure 6g,h**). Because these predictors are trained largely on human and other eukaryotic disordered proteins, we report only the internally controlled contrasts among tardigrade groups rather than absolute scores. As a homology-based negative control, an all-versus-all alignment-free homology comparison of the intrinsically disordered regions across the higher-disorder group (SHARK-Dive^34^) does not organize these proteins into the two compositional classes. The resulting unsupervised clustering barely agrees with the compositional split (adjusted Rand index 0.01 at k = 2 and at most 0.17 up to k = 10; **Supplementary Figure 6i,j**).

Next, we tested predicted secretion and codon GC composition. A signal-peptide and topology scan predicts classical secretion (a signal peptide without a transmembrane helix) for 40.0% of the higher-disorder group and 35.2% of the lower-disorder group, versus 22.7% of annotated proteins (**Fig. 3c**). Two further predictors, a stricter von Heijne-type rule score and an independent convolutional deep-learning model^35^, confirm the enrichment over annotated proteins (**Fig. 3d**; deep-learning model: 29.5% of the higher-disorder group versus 13.7%, **Supplementary Figure 6k**). Within the higher-disorder group, the two predictors agree protein by protein (**Supplementary Figure 6k**). However, neither predictor separates the higher-disorder from the lower-disorder group (29.5% versus 26.3%; von Heijne 15.3% versus 14.7%). Because both dark groups are enriched and most proteins of each are not predicted to be secreted, we report secretion as a property of the conserved dark core rather than of the higher-disorder group alone. The higher-disorder group is also shifted towards amino acids with GC-rich codons (codon GC proxy; median 0.524 versus 0.490 for annotated proteins). By contrast, the lower-disorder group does not differ from the background (**Fig. 3e**). We report this as a compositional observation, not evidence of a specific evolutionary origin. The higher-disorder group is also less often traceable to the heterotardigrade *E. testudo* than the lower-disorder group (6.0% versus 14.9%; **Supplementary Figure 1i**). Taken together, these results indicate that the higher-disorder group is a compositionally specific polyampholyte-rich group that includes the known anhydrobiosis effectors and is distinct from the candidates with lipid-pocket-like motifs.

### The conserved dark core is induced under specific stresses

To test whether the dark proteome is involved in stress responses, we re-analysed published RNA-seq data from two tardigrade species subjected to ionizing radiation. *H. exemplaris* data were analysed with PyDESeq2, whereas the *R. varieornatus* series was treated descriptively because it contains technical rather than biological replicates (Methods).

In *H. exemplaris*, the ionizing radiation series shows that dark core induction is not uniform across different doses. Enrichment is negligible at 100 gray (Gy) (1.05×), has its largest point estimate in the 500 Gy condition (1.39×), and is not significant at 2,180 Gy (1.11×; **Fig. 4a**). However, dose is confounded with exposure duration in this dataset (**Supplementary Figure 7a**; Methods). As these conditions are not a clean dose series, we describe this as enrichment in the 500 Gy condition, not a dose peak or dose response. On the pooled irradiation contrast, the log2 fold changes of the conserved dark core are shifted slightly upward relative to non-dark genes (median 0.095 versus 0.026; Cliff’s δ = 0.05, two-sided Mann-Whitney p = 2.3×10⁻³). The conserved dark core is also over-represented among the pooled induced genes (1.30×; **Supplementary Figure 8a**). Therefore, the pooled response also shows the enrichment, although only the 500 Gy condition reaches significance when the doses are tested separately.

**Fig. 4.**
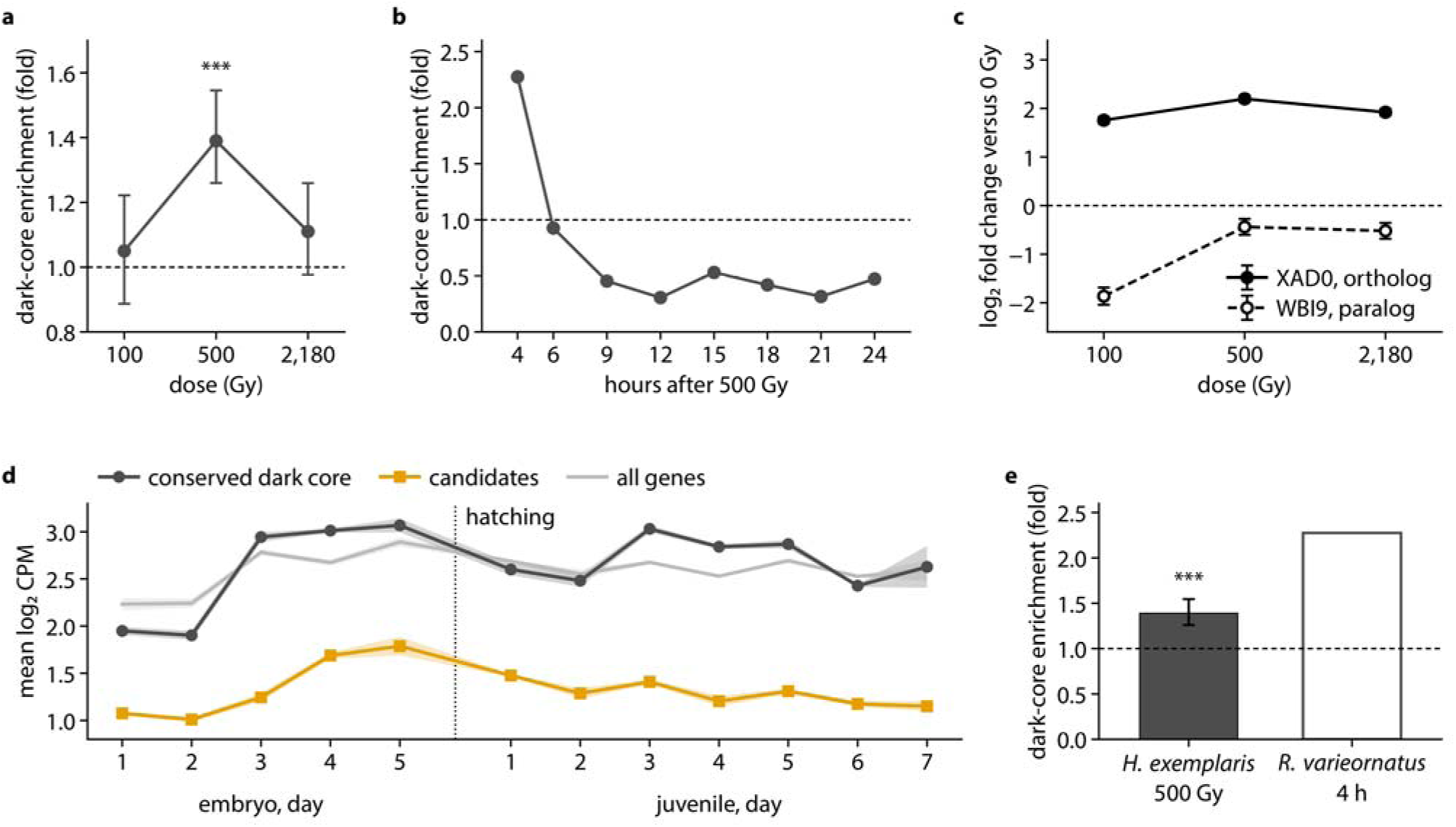
The conserved dark core is induced in the 500 Gy/exposure-duration condition in *H. exemplaris* and is developmentally dynamic. a, Enrichment of the conserved dark core among ionizing-radiation-induced genes in *H. exemplaris*, each dose tested separately. Fold over the dark-core share of all tested genes, with Wilson 95% confidence interval. Two-sided Fisher exact test: 100 Gy, p = 0.56; 500 Gy, p = 1.2×10^−10^; 2,180 Gy, p = 0.083, BH q = 0.12 across the three tests. Asterisks in a and e denote the two-sided Fisher enrichment significance versus all tested genes (*** p < 0.001; ** p < 0.01; * p < 0.05; n.s. not significant). b, Dark-core enrichment among induced genes in *R. varieornatus* after 500 Gy, shown without confidence interval or significance test. Three technical libraries per timepoint, each timepoint against the controls; no biological replication. c, A0A1W0XAD0, one of the two closest *H. exemplaris* homologs of the *H. henanensis* radiation-induced disordered protein TRID1^12^, is up-regulated at every *H. exemplaris* dose, whereas the more divergent paralog A0A1W0WBI9 is down-regulated. Values are log2 fold change ± SE from one PyDESeq2 fit over all 12 libraries (Wald contrasts against 0 Gy; A0A1W0XAD0 at 500 Gy, adjusted p = 1.8×10^-225^). d, Developmental expression from egg to juvenile. Mean log2 counts per million (CPM) over the conserved dark core, over the 37 of the 39 candidates with a BV898 locus and over all genes (mean ± SEM over the three libraries per stage). Per-gene dynamic range: conserved dark core (1,407 genes) against the other expressed genes (13,716), two-sided Mann-Whitney p = 5.0×10^-90^. The 22 expressed candidates against the rest of the dark core, p = 3.0×10^-4^, and against the other genes, p = 0.14. e, Dark-core radiation enrichment shown separately for the two designs. For *H. exemplaris*, the 500 Gy/exposure-duration condition is shown with Wilson 95% confidence interval and two-sided Fisher exact test. For *R. varieornatus*, the 4 h timepoint is a descriptive point estimate drawn as an open bar with no interval. The two irradiation designs differ and are not compared statistically.

We next asked whether a similar response is visible in *R. varieornatus*, a second radiotolerant eutardigrade, using a published 500 Gy gamma pulse-chase series (27 libraries, eight timepoints; GSE166661)^36^. As the three libraries per timepoint are technical replicates, we draw no inferential or cross-species replication claim from this series. Descriptively, the dark-core enrichment among induced genes is 2.3-fold at 4 h, at baseline at 6 h (0.93-fold) and below baseline from 9 h on (0.31- to 0.53-fold; **Fig. 4b**). From 9 h, 314 to 543 genes are induced at each timepoint, against 109 and 116 at 4 and 6 h, while the dark-core orthologs among them stay between 12 and 19 (**Supplementary Figure 7b**). Pooling all irradiated timepoints removes the early transient (10 dark-core orthologs among 267 induced genes, 0.45-fold), consistent with a signal defined by its timing rather than by overall induction.

As an orthogonal positive control, we mapped TRID1, a radiation-induced disordered protein recently characterized in *H. henanensis*^12^, onto our *H. exemplaris* dark core. The two closest *H. exemplaris* homologs of TRID1 (A0A1W0XAD0 and A0A1W0XAC4, both 44% identity) lie in the conserved dark core and the higher-disorder group. A0A1W0XAD0 is strongly radiation-induced at every dose (log2 fold change +2.2 at 500 Gy; **Fig. 4c**), A0A1W0XAC4 has no BV898 locus and could not be tested, and a more divergent paralog (A0A1W0WBI9, 39% identity) is down-regulated. We did not infer phase separation for these proteins from sequence predictors, because neither catGRANULE nor the prion-like-domain predictor PLAAC singles out TRID1 (**Supplementary Figure 7c,d**). In catGRANULE, TRID1 (0.405) and the CAHS proteins P0CU43 and P0CU47 (0.43 and 0.44) score below the median of the higher-disorder group (0.475) and no higher than the *H. exemplaris* and *R. varieornatus* homologs of TRID1 (0.44 to 0.48; **Supplementary Figure 7c**).

Beyond radiation, the conserved dark core is also over-represented among the genes induced by desiccation (1.47×) and by the radiomimetic bleomycin (1.67×; **Supplementary Figure 8a**). Among the 804 conserved-dark-core proteins with a gene tested in all three experiments, most bleomycin-induced genes are also radiation-induced (13 of the 14, against 1.8 expected; **Supplementary Figure 8b**). In this protein-level count, the proteins with a desiccation-induced gene overlap neither set beyond chance. However, the radiation-desiccation result depends on the mapping between bHd gene models and reference proteins (**Supplementary Note 1**). Under desiccation, two of the three bHd gene models to which the five CAHS proteins map are induced (P0CU47 and P0CU43; **Supplementary Figure 8c**), and the third, shared by P0CU45, P0CU46 and P0CU50, is not.

We then tested the two-group prediction directly by asking whether induction is preferential to the higher-disorder rather than the lower-disorder group within the conserved dark core. The higher-disorder group is induced more often than the lower-disorder group under desiccation (19.7% versus 11.0% of the bHd gene models of each group) and in the 500 Gy condition (23.1% versus 14.1%; q < 0.01 for both; **Supplementary Table 3**). The difference is not significant at the other radiation doses, under bleomycin, or when radiation doses are pooled (pooled radiation: 16.4% versus 12.9%). This suggests that greater induction of the higher-disorder than the lower-disorder group holds for specific stress contexts rather than as a general response across all stressors. Both group differences persist at a 50% coverage threshold for query and target, whereas the bleomycin enrichment and the upward shift on the pooled irradiation contrast do not (**Supplementary Note 1**).

Finally, the whole dark core and its candidate subset differ in developmental expression dynamics. Across an independent egg-to-juvenile developmental series, the conserved dark core as a whole is far more transcriptionally dynamic than the other expressed genes (median per-gene dynamic range 4.6 versus 3.0 log2 units; mean trajectories in **Fig. 4d**). By contrast, the 22 expressed candidates (of the 37 with a BV898 locus) vary less than the rest of the dark core (median 2.5 versus 4.6 log2 units) and do not differ significantly from the other genes. The candidates are also not over-represented among stress-induced genes (**Supplementary Figure 8d**). Taken together, the dark-core radiation signal is largest in *H. exemplaris* in the 500 Gy condition and appears in *R. varieornatus* as an early transient (**Fig. 4e**).

## Discussion

Here we report a structure-first census of the tardigrade dark proteome. We found that the conserved core of the *H. exemplaris* dark proteome is not a homogeneous population of proteins. It comprises two groups (under the selected disorder model) with two compositional profiles. The lower-disorder group includes a subset of 39 proteins, enriched in predicted transmembrane helices, with candidate lipid-pocket-like motifs (of 1,133 lower-disorder proteins). The higher-disorder group has a polyampholyte class that contains all five CAHS proteins alongside a smaller glycine- and low-complexity-rich class with more Q/N-rich windows. The two groups differ in composition, predicted structure and induction under some of the stresses tested, and collapsing them into one would obscure these differences.

The two groups differ in ways that suggest different roles. The higher-disorder group is induced more often than the lower-disorder group under desiccation and in the 500 Gy/exposure-duration condition, where its induced fraction is 1.8 and 1.6 times that of the lower-disorder group, but not under the other conditions tested. The higher-disorder group contains the known CAHS effectors, shares the lower-disorder group’s enrichment for predicted signal peptides over annotated proteins and has compositional features in common with characterized anhydrobiosis proteins. It is also less often traceable to the heterotardigrade *E. testudo* than the lower-disorder group (**Supplementary Figure 1i**). These properties are consistent with a lineage-restricted set of candidate environmental-stress proteins. These group-level associations do not establish a shared mechanism across all proteins of the group, which will need experimental validation. Within the lower-disorder group, the candidates with lipid-pocket-like motifs differ: they are largely predicted to be membrane embedded, and are not over-represented among induced genes under any stressor we tested. The expressed candidates also vary less across development than the rest of the dark core. Our data are therefore consistent with a conserved dark core that spans at least two operational groups: an inducible higher-disorder group and a smaller set of conserved candidates with lipid-pocket-like motifs. This distinction becomes apparent from characterizing the whole set rather than the known families within it.

The lipid-pocket analysis addresses a signal that the protein-language-model census did not test directly: a discontinuous three-dimensional residue constellation. In our protein-language-model census, at least one Gene Ontology (GO) term was transferred to 38% of the conserved dark core at 5.5× the decoy rate (**Supplementary Figure 9a–c**). Prior work placed the known disordered tolerance proteins, CAHS and Dsup, among its highest-scoring candidates^24^. We did not directly cross-tabulate the candidates against language-model assignments, so we do not claim they are missed by embedding methods. That 39 conserved dark proteins have candidate lipid-pocket-like motifs spanning sterol, phosphoinositide and nuclear-receptor-ligand chemistries is structural-motif evidence that part of the tardigrade dark proteome is associated with predicted membrane and lipid-related features. This finding motivates direct binding assays and tests of possible roles in tardigrade lipid biology and stress tolerance; the motifs do not yet establish lipid binding or a protective mechanism.

The higher-disorder group remains difficult to annotate with the structural methods used here. Our structure-based analyses focus on the lower-disorder group, and the higher-disorder group is characterized compositionally, not mechanistically. The excess disorder of dark proteins is not a tardigrade trait, however. In the eight other ecdysozoan proteomes tested, proteins without an InterPro cross-reference are more disordered than annotated proteins by a similar margin. Core analogues of a nematode pair and a dipteran pair hold as large or larger shares of higher-disorder proteins (**Supplementary Figure 1f–h**). Furthermore, the binding evidence is computational throughout, the Boltz-2 co-fold is a prediction, and it is mixed (four of six candidate pairs above the negative control). The lipid-pocket-like motif calls therefore rest primarily on motif geometry, cross-species motif-region proximity and predicted membrane association, and the co-folded poses do not support binding at the matched motif. Among the six co-folded candidates, PITPNA has the highest ligand-interface confidence and a specific motif of the conserved class, although its binding probability is slightly below that of the negative control. We would therefore prioritize this candidate for a first experimental binding assay.

Furthermore, the census is biased towards Eutardigrada and centred on one species. Heterotardigrada are barely sequenced (the Tardigrada tier rests on a translated search of one *E. testudo* genome). The full per-species structural census across all available genomes awaits the structures we do not yet have for the assembly-only proteomes, and lineage-specific adaptation is already documented across tardigrade lineages^11,25^. The transcriptomic evidence spans three stressors in *H. exemplaris*; a published *R. varieornatus* pulse-chase series shows a consistent early pattern but has only technical replicates and is used descriptively, so no cross-species statistical replication is claimed. Nonetheless, the conserved dark core is not a single homogeneous class.

Together, these observations indicate that the conserved dark core of *H. exemplaris* is compositionally structured, shows higher estimated pairwise nonsynonymous divergence than sampled annotated controls and is transcriptionally responsive to specific stresses. These observations also indicate that the organization of a dark proteome becomes apparent when structure and composition are analysed in addition to sequence. As every sequenced lineage has a dark proteome, the two-axis strategy used here could be applied to other organisms with sequenced genomes. This strategy combines a structural motif search for the lower-disorder group with charge patterning and composition for the higher-disorder group, tied together by conservation and expression.

## Material & Methods

### Data sources

All analyses used publicly available data (see Data Availability). Proteomes: *Hypsibius exemplaris* (UniProt^37^ UP000192578; assembly GCA_002082055.1^11^), *Ramazzottius varieornatus* (UP000186922; GCA_001949185.1^7^), *Paramacrobiotus metropolitanus* (GCF_019649055.1^38^), and *Hypsibius henanensis* (NGDC Genome Warehouse GWHDUDB00000000^12^, BioProject PRJCA019664). UniProt data (proteomes, InterPro cross-references and GO annotations) were retrieved on 2 July 2026. For the heterotardigrade *Echiniscus testudo*, the genome assembly and Augustus gene models^25^ were obtained from figshare (doi:10.6084/m9.figshare.13060634.v1). Protein structures were retrieved from the AlphaFold Protein Structure Database^16^ (v6) for the two UniProt reference proteomes. Structures were predicted de novo in two places: the Boltz-2 co-fold complexes, and the cross-species candidate-ortholog monomers used for the structural pocket-conservation test, which were predicted with Boltz-2 using multiple sequence alignments (MSAs) obtained from the ColabFold^39^ MSA server where AlphaFold DB models were unavailable. RNA-seq: desiccation (Gene Expression Omnibus, GEO, GSE94295)^11^, bleomycin (GSE253470)^26^, and ionizing radiation (GSE240501)^26^, all in *H. exemplaris*; and the *R. varieornatus* gamma-radiation pulse-chase series (GSE166661/SRP306097)^36^; peptide identifications: PRIDE PXD047724.

### Dark set and conserved dark core

Dark proteins were defined as those lacking an InterPro cross-reference in the UniProtKB entries of the two reference proteomes. InterProScan was not run locally, and the proteomes and genome assemblies of the other species were used only as search targets. The conserved dark core was defined as proteins dark in both *H. exemplaris* and *R. varieornatus*. Core proteins were identified by reciprocal MMseqs2^40^ (release 18-8cc5c) searches of the *H. exemplaris* dark set against the *R. varieornatus* proteome and of the *R. varieornatus* proteome against the full *H. exemplaris* proteome. The searches used -s 7.5, E-value 10⁻³ and --max-seqs 300, with the best hit taken by bit score. Reciprocal best hits are the mutual top hit in both search directions. Homolog presence (shared across lineages) was used as the primary trust axis, with reciprocal best hits reported as the high-confidence tier. No alignment-coverage threshold was applied (**Supplementary Note 1**).

### Conservation tiers

The four-species conservation ladder added *P. metropolitanus* (a Macrobiotoidea outgroup to the two Hypsibioidea species) and *H. henanensis* (a congener), assigning each dark gene to the deepest tier at which a homolog was detected (Eutardigrada deep → Hypsibioidea → *Hypsibius* genus → *H. exemplaris*-only). Homologs in *P. metropolitanus* and *H. henanensis* were detected with the same MMseqs2 settings. A homolog is any hit at E ≤ 10⁻³. The five-tier ladder (**Fig. 1a**) adds a Tardigrada tier for proteins with a homolog in the heterotardigrade *E. testudo*. The *E. testudo* gene models are given as transcript spans without exon or coding-sequence coordinates. Therefore, the 20,832 *H. exemplaris* proteins were searched against the genomic spans of the 42,608 *E. testudo* gene models with a translated MMseqs2 search (--search-type 2, -s 7.5, E-value 10⁻³, --max-seqs 300). The spans include introns, which makes the search conservative for multi-exon genes. As a false-positive control, the search was repeated with every query sequence reversed (**Supplementary Figure 1i**). Rates of *E. testudo* homologs between groups were compared by two-sided Fisher’s exact tests with Benjamini-Hochberg correction across the five comparisons (**Supplementary Figure 1i**).

### Pairwise nonsynonymous divergence

Nonsynonymous divergence (dN) was estimated on strict reciprocal-best-hit (RBH) pairs between *H. exemplaris* and *R. varieornatus*. RBH pairs were defined by an all-versus-all bidirectional MMseqs2^40^ (release 18-8cc5c) search of the 20,832 *H. exemplaris* against the 22,940 *R. varieornatus* proteins (-s 7.5, E-value ≤ 1×10⁻³, --max-seqs 50). Only mutual best hits by bit score were retained. The search yielded 9,010 genome-wide RBH pairs, each with a unique partner. From these, a fixed-seed random sample (seed 42) of 200 conserved-dark-core pairs and 200 annotated (InterPro-positive) control pairs was drawn. The 9 candidates that are themselves strict RBH pairs were added (**Supplementary Note 1**). Per pair, coding sequences were retrieved from EMBL/NCBI, translated, and aligned as proteins with a global Biopython 1.87 PairwiseAligner (BLOSUM62; gap-open −10, gap-extend −0.5); nucleotides were threaded back onto the protein alignment and only ungapped codon columns retained. Pairs with an internal stop codon or a translated length below 30 residues, or with fewer than 20 retained codons after gap removal, were excluded. Nonsynonymous divergence was computed by the Nei-Gojobori (NG86) method^41^ (Bio.codonalign). Synonymous divergence (dS) was computed by the same method with the Jukes-Cantor correction. Because dS is saturated at this divergence (**Supplementary Figure 1a**), only relative pairwise dN is reported. The conserved dark core was compared with the annotated controls by a two-sided Mann-Whitney test with Cliff’s δ as the effect size. The length-controlled comparison was a two-sided Mann-Whitney test on the residuals of rank dN after linear regression on rank aligned-codon count. The comparison was also repeated within bins of pairwise amino-acid identity. Candidate dN values (**Supplementary Table 4**) are individual descriptive estimates and are not pooled into the group comparison. Mutual rank-1 best hits are used as an orthology proxy and are not phylogenetically reconciled one-to-one orthologs. Per-pair identity, coverage and retained-codon counts are given in the repository (data/dnds_pairs_with_coverage.csv).

### Mass-spectrometry detection of dark proteins

Peptide-level identifications were taken from PRIDE PXD047724^26^, which searched the same *H. exemplaris* UniProt reference proteome used here, so dark proteins were searchable by construction. The four Progenesis fraction exports were pooled. A protein was counted as detected by at least one or by at least two distinct peptide sequences, the latter matching the source study’s own reporting criterion. Because detection scales with the number of distinguishable peptides, each proteome entry was digested in silico (trypsin, up to two missed cleavages, 7 to 50 residues) and its uniquely identifying peptides were counted. Entries with none (96 dark, 143 annotated) were excluded. Dark proteins were compared with annotated proteins matched in twenty quantile bins of length or of unique-peptide count, and by logistic regression of detection on dark status with log10 length, log10 of the unique-peptide count plus one, and disorder fraction as covariates. Conservation-depth effects were tested within dark proteins with the same covariates, coding depth from 0 (*H. exemplaris* only) to 4 (Tardigrada; 3, Eutardigrada, in the four-species ladder), so that odds ratios are per tier of greater depth. The outcome was detection by at least two distinct peptides.

### Disorder and composition

Per-residue disorder was predicted with metapredict^27^ (package 3.0.2, default V3 network). The disordered fraction is the proportion of residues scoring at least 0.5, the default threshold. The unbiased compositional scan computed 28 sequence features for the conserved dark core and the annotated proteome. The features were length, Shannon entropy of the amino-acid composition, grand average of hydropathy (GRAVY), net charge, the fractions of charged, aromatic, disorder-promoting and order-promoting residues, and the 20 amino-acid frequencies. The two sets were compared by two-sided Mann-Whitney U tests with Benjamini-Hochberg correction, with Cliff’s δ as the effect size. Confounds were controlled with a length-matched annotated set and with an annotated set matched jointly on length and disorder-promoting-residue fraction (sampling without replacement within bins). The conserved dark core was split at a predicted disordered fraction of 0.5 into a lower-disorder and a higher-disorder group. A two-component Gaussian mixture (scikit-learn^42^, full covariance) fits the distribution of the disordered fraction far better than one component (difference in Bayesian information criterion, ΔBIC = 687). The two components cross at a disordered fraction of 0.51, so the cut at 0.5 lies at the boundary between them. Charge-patterning metrics (κ, FCR, NCPR) for the higher-disorder group were computed with localCIDER^28^. Low-complexity content was computed as the fraction of residues in 20-residue windows with Shannon entropy below 3.0 bits. Subclasses within the higher-disorder group were resolved by k-means clustering of 12 features scaled to zero mean and unit variance. The features were the maximum Q/N fraction in an 80-residue window, low-complexity fraction, κ, FCR, NCPR, fraction of disorder-promoting residues, hydropathy, and the Q, N, S, G and P fractions. The number of classes, k = 2, was chosen by silhouette score among k = 2 to 6.

### Comparison with other ecdysozoan proteomes

To test whether the excess disorder of dark proteins is specific to tardigrades, the dark definition and the disorder prediction were applied unchanged to ten ecdysozoan reference proteomes retrieved from UniProt on 4 October 2026 (release 2026_03). The set comprised the two tardigrades, four arthropods (*Drosophila melanogaster* UP000000803, the anhydrobiotic midge *Polypedilum vanderplanki* UP001107558, *Daphnia magna* UP000076858 and *Strigamia maritima* UP000014500), three nematodes (*Caenorhabditis elegans* UP000001940, *Brugia malayi* UP000006672 and *Trichinella spiralis* UP000054776) and the priapulid *Priapulus caudatus* (UP000695022). For each proteome, the difference between the mean disordered fraction of dark and annotated proteins was computed raw and adjusted for length. The adjustment used differences within seven length bins with edges at 150, 250, 350, 500, 750 and 1,200 residues, weighted by the number of dark proteins per bin. The 95% percentile intervals were taken from 2,000 bootstrap draws within each group. The decision rule was fixed before any comparator was analysed. The gap would count as specific to tardigrades only if both tardigrades exceeded every comparator on both measures. Conserved-dark-core analogues were built for *D. melanogaster* with *P. vanderplanki* and for *C. elegans* with *B. malayi* with the search settings and partition rule of the main analysis.

### Structural census of the lower-disorder group

AlphaFold^15^ DB models were available for 1,114 of the 1,133 lower-disorder group proteins. The remaining 19 have no deposited model and could not enter the structural census. Foldseek^18^ searched the structurally high-confidence core (mean pLDDT ≥ 70) against the PDB^43^ and Swiss-Prot AlphaFold databases (324,204 and 590,183 entries). A model had a confident structural match when at least one of its hits had a TM-score of at least 0.5 normalized by query length and a Foldseek probability of at least 0.9. Foldseek (release 10-941cd33, 3Di+AA Gotoh-Smith-Waterman) searches used -e 0.01 -a --max-seqs 100. Recurrent unmatched folds were defined by clustering all models with Foldseek (--min-seq-id 0.0 -c 0.7 --cov-mode 0 -e 0.01) and keeping clusters whose representative and at least one other member are high-confidence models without a confident match. Functional site search used Folddisco^20^ with a curated 27-family atlas of lipid-binding-pocket motifs defined on ligand-bound reference structures (described below).

### Transmembrane topology, domains and metal sites

Transmembrane topology was predicted directly from the AlphaFold models. A transmembrane helix was an α-helix of ≥ 15 residues with mean hydropathy ≥ 1.0 and apolar fraction ≥ 0.5. Proteins with at least three such helices were counted as polytopic. CATH^44^ domain assignment used structural search against CATH50 (Foldseek databases build, 195,223 domain representatives). The search used -e 0.01 -a --max-seqs 50, and the superfamily was read from the target identifier. A confident assignment used the criteria of the structural census above. Transmembrane and secondary-structure assignment used Biotite^45^ (v1.4.0) with the Kyte-Doolittle hydropathy scale. Candidate metal sites were defined as clusters of at least three side-chain donor atoms (His Nδ1 or Nε2, Cys Sγ, Asp Oδ, Glu Oε) from three different residues within 6 Å of one another. For each model the cluster with the most distinct residues was kept. A candidate site was retained only when the mean pLDDT of its coordinating donor atoms was at least 70.

### Lipid-pocket atlas and motif search

A curated atlas of 27 lipid-binding-pocket motifs was assembled to span the structural and chemical diversity of lipid handling (one motif per family; **Supplementary Table 1**). For each family a discontinuous pocket motif was defined on a single ligand-bound (holo) experimental structure. The structure was human for 22 of the 27 families and rabbit, bovine, rat, mouse or yeast for the other five (**Supplementary Table 1**). Pocket residues were those with any heavy atom within 4.5 Å of the bound ligand. The contacting residue positions were then transferred to the AlphaFold model of the reference protein (human for 26 of the 27 families; yeast Osh4 for OSBP/ORP) by the residue-numbering offset between the two sequences. An alignment-based mapping was the fallback when the offset gave less than 60% identity. The sequence identity of the holo-to-reference mapping was 0.62 to 1.00. The geometric motif was defined on that model (motifs of 8 to 49 residues; lowest reference-model pLDDT within a motif 60 to 96). Each motif was searched with Folddisco against an index (Folddisco 2-9375a2d) of the 1,114 AlphaFold models of the lower-disorder group. Matches were scored by inverse document frequency (IDF) weight. Significance was assessed per family against a decoy null of 1,000 size-matched random residue constellations drawn from the same reference structure (per-family seeded). The enrichment z-score was z = (real_max − decoy_mean) / decoy_sd. An empirical one-sided p value, p = (1 + #{decoys ≥ real_max}) / (1 + N), was also computed and corrected across the 27 families by the Benjamini-Hochberg procedure. A family was counted as recovered when q < 0.05 (all recovered families also satisfy z ≥ 2). For downstream prioritization, the five highest-IDF hits above the fixed family threshold (mean plus three standard deviations of the decoy maximum IDF) were retained for each recovered family, mean target pLDDT ≥ 70 was then required, and proteins were de-duplicated across families. The procedure produced a 39-protein family-balanced ranked shortlist, not the complete set of threshold-positive proteins, which is larger. For robustness, the complete threshold-positive set was compared with the high-confidence screened models that pass no family threshold, for membrane topology and conservation depth (two-sided Fisher’s exact tests with Benjamini-Hochberg correction; **Supplementary Figure 2c** and **Supplementary Data 1**). The complete set holds every stored match above a family threshold with mean pLDDT ≥ 70. Folddisco stored at most 200 matches per family, so families at that limit are lower bounds. **Supplementary Figure 2d** gives the number of proteins passing each family threshold.

### Sequence conservation of motif residues

For all 39 candidates, pocket-residue conservation was computed as percent identity of the aligned pocket residues versus the rest of the protein across one-way best-hit homologs in each of the three other species. Sequences were aligned globally with the Biopython^46^ PairwiseAligner (BLOSUM62, gap opening −11, extension −1). Because distinct *H. exemplaris* queries can share a best-hit target sequence, per-candidate deltas were averaged within each target identifier. The target means were tested by a paired two-sided Wilcoxon test with Benjamini-Hochberg correction across the three species.

### Cross-species structural motif-region proximity

To test whether the candidate pockets are conserved as structure rather than only as sequence, orthologs of the 39 candidates in *P. metropolitanus* and *H. henanensis* were folded as monomers with Boltz-2^47^. Folding used a single chain, an MSA from the ColabFold server and no affinity module (NVIDIA A800). The candidate ortholog set (69 candidate species pairs across all 39 candidates) was folded. The pairs involve 51 distinct Boltz-2 models (19 *P. metropolitanus* and 32 *H. henanensis*; some models are the best hit of more than one candidate). Of these models, 38 had a predicted template modelling score (pTM) ≥ 0.7 (median 0.77). All 69 superpositions onto the AlphaFold DB *H. exemplaris* candidate model completed with the tmtools 0.3.0 implementation of TM-align^48^. The analysis was then restricted to RBH ortholog pairs, since a one-directional best hit at low identity is not reliable evidence of orthology (**Supplementary Note 1**). The RBH filter retains 35 of the 69 completed pairs (23 candidates, 12 with RBH orthologs in both species). These 35 pairs are the set used for **Supplementary Figure 4c–e**. Because the observations are clustered, the comparison is exploratory. For every *H. exemplaris* pocket residue (the Folddisco tardi_pocket set) the distance to the nearest ortholog Cα after superposition was measured. The fraction of pocket residues within 4 Å was compared with a size-matched random set of non-pocket residues from the same protein. To avoid pseudoreplication, per-pair fractions were first averaged to one value per *H. exemplaris* protein (23 proteins). The pocket-versus-control difference was then assessed by a paired two-sided Wilcoxon signed-rank test on these per-protein means. The measure describes spatial proximity of mapped motif residues after superposition, not conservation of homologous aligned residues or side-chain geometry.

### Cavity search

Cavity geometry was assessed with fpocket^49^ (version 4.2.3); the residues lining any predicted cavity of a model were pooled. A motif counted as cavity-confirmed when at least half of its residues line one or more of these cavities and this fraction exceeds the mean of 200 random residue sets of the same size from the same model by at least two standard deviations.

### Co-fold binding test

Six candidate lipid pairs (four with motifs of the conserved class, two of the divergent class) were co-folded with Boltz-2^47^ (affinity head) on an NVIDIA A800 GPU. One negative control, a candidate paired with a mismatched lipid, was co-folded in the same way. Boltz-2 was run with --recycling_steps 3, --diffusion_samples 5 and MSA from the ColabFold MSA server (--use_msa_server). Binding was scored by the binding probability of the Boltz-2 affinity module. A pose test measured the fraction of protein residues within 4.5 Å of the co-folded ligand that belong to the Folddisco^20^ motif of the family whose lipid was co-folded, relative to the motif’s share of the protein length. The motif class is a property of the atlas family in the human proteome, not of the tardigrade protein. When the atlas was assembled, each motif was searched with Folddisco against the AlphaFold models of the human proteome. The human members of its family were then counted among the hits (reviewed UniProt entries with the Pfam domain of the family; for nuclear receptors and calycins, the subfamily with the same ligand). The four motifs of the conserved class in this test find all or most members of their family (PITPNA 5 of 5, RXRA 3 of 3, NR1H3/LXRα 2 of 2, GLTP 4 of 5). The two motifs of the divergent class find only their reference protein (GM2A 1 of 4, START/CERT1 1 of 15).

### Signal peptides and topology classes

Signal-peptide propensity was scored in two ways. The first was a von Heijne-type rule score^50,51^ over candidate cleavage sites after residues 15 to 30. The score combined h-region hydropathy, positive n-region charge, and small residues at positions −3 and −1 with a non-small residue at −2. A protein was positive at a score of at least 0.5. The second, an independent deep-learning check, was the eukaryotic convolutional-ensemble predictor DeepSig^35^ (20-model ensemble, N-terminal 96 residues, default class threshold 0.725). DeepSig was run locally from the released eukaryotic network weights. A protein was called positive at a mean signal-peptide probability at or above that threshold. The cleavage-site refinement step of DeepSig does not change this call and was not run. The secretion and topology classes shown in **Fig. 3c** were assigned by a sequence-based heuristic. A signal peptide was called when a hydrophobic segment of at least 7 residues started within residues 2 to 15 and ended by residue 30. The segment needed a mean Kyte-Doolittle hydropathy above 1.6 and at most one D, E, K, R, N or Q. Transmembrane helices were counted as runs of the 19-residue moving average of Kyte-Doolittle hydropathy above 1.6, centred beyond residue 30 so that the signal peptide was not counted. The heuristic gave four classes: secreted (signal peptide, no transmembrane helix), membrane with signal peptide, membrane without signal peptide and intracellular.

### Predicted biophysical properties

Sequence-based biophysical properties of the higher-disorder group were computed with four predictors. The properties are reported as internally-controlled contrasts against the lower-disorder group and a random annotated background (n = 1,500). Length was controlled by rank-ANCOVA (least-squares regression of the ranked property on log length and group). Single-chain ensemble dimensions (radius of gyration, end-to-end distance, Flory scaling exponent ν, asphericity) were predicted with ALBATROSS as implemented in sparrow (batch mode, network v2)^29^. Liquid-liquid phase-separation propensity was scored with the catGRANULE 2.0 ROBOT ONLY_PHYSCHEM random-forest model (per-protein probability from 82 physicochemical residue scales)^30^. Per-residue π-π contact propensity (PScore)^31^ and secondary-structure propensity were taken from sparrow and summarized per protein as the sequence mean. Q/N-rich windows were scored with a custom Q/N-rich sliding-window algorithm (following the PLAAC concept^32^ but not the PLAAC program; maximum Q/N-residue fraction in an 80-residue sliding window) applied identically to the higher-disorder group, the lower-disorder group, and the two classes of the higher-disorder group. A protein was counted as carrying a Q/N-rich window when this score exceeded 0.30, and the higher- versus lower-disorder fractions were compared by Fisher’s exact test. Homotypic self-association was estimated as the FINCHES mean-field interaction parameter ε(seq, seq) under the Mpipi force field (aliphatic and charge weighting on). A value of ε < 0 is net attractive^33^. The parameter was length-normalized per residue. Sequences containing non-canonical residues (three of 765) were excluded. Statistical contrasts used the two-sided Mann-Whitney U test with Cliff’s δ as the effect size, and Fisher’s exact test for domain-presence fractions.

### Alignment-free homology of disordered regions

As a homology-based negative control, alignment-free intrinsically-disordered-region homology was computed for all pairs of the higher-disorder group with SHARK-Dive^34^ (bio-shark, ten-model ensemble). The resulting pairwise similarity matrix holds 289,941 pairs over 762 sequences, after excluding the three non-canonical sequences. Because each protein contributes to many pairs, the pairwise similarities are not independent, and no p value is attached to the pairwise-similarity contrast. Within-class and between-class similarity are summarized descriptively (medians and Cliff’s δ). Average-linkage hierarchical clustering on 1 − similarity, cut at k = 2, 3, 4, 5, 6, 8 and 10, was compared with the composition-based two-class labels by the adjusted Rand index.

### Differential expression

Raw radiation RNA-seq reads (*H. exemplaris* and *R. varieornatus*) were pseudo-aligned with kallisto^52^ v0.52.0 and quantified against species-matched coding-sequence references. Differential expression was computed with PyDESeq2^53^ (v0.5.4; median-of-ratios normalization, dispersion shrinkage, Wald test, DefaultInference with n_cpus = 1). For each contrast a gene was called induced at padj < 0.05 and log2 fold change > 1 relative to its own control. Dark-core enrichment was quantified in two ways. First, a Fisher exact test was run on the 2×2 table of induced and not induced, dark-core and other genes. The fold enrichment is the dark fraction of induced genes divided by the dark fraction of all tested genes. A Wilson 95% confidence interval was propagated to the fold for *H. exemplaris* only; the descriptive *R. varieornatus* series has no interval. Second, the log2 fold change distributions of conserved-dark-core and non-dark genes on the pooled ionizing-radiation contrast (all irradiated libraries against the controls) were compared by a two-sided Mann-Whitney U test, which needs no threshold. Tested genes are the genes with a non-missing adjusted p value in that contrast for each radiation dose and each *R. varieornatus* timepoint. For the pooled radiation, desiccation and bleomycin contrasts they are all genes retained in the fit (total count of at least 10). In these contrasts, a gene without an adjusted p value counts as not induced.

### Ionizing-radiation series

*H. exemplaris* ionizing radiation used GSE240501 (a SubSeries of the SuperSeries GSE253471, BioProject PRJNA1003921; 0/100/500/2,180 Gy, three replicates per dose). The data were analysed with one PyDESeq2 fit over all 12 libraries (design ∼dose, Wald contrasts of each dose against 0 Gy). The BV898 locus-tag transcriptome was used throughout. In this study dose is confounded with exposure duration. The source study describes the 100 Gy and 2,180 Gy doses as delivered over one hour and over approximately 24 hours. At its reported dose rate of 1.4251 Gy per minute, the calculated irradiation times are 1.2 h, 5.8 h and 25.5 h for 100, 500 and 2,180 Gy^26^. *R. varieornatus* used GSE166661/SRP306097 (single 500 Gy ^60^Co gamma pulse followed by a recovery chase at 4/6/9/12/15/18/21/24 h, plus three non-irradiated controls; 27 single-end libraries, SRR13696355 to SRR13696381). Reads were quantified with kallisto (single-end mode, mean fragment length 200, standard deviation 20) against the NCBI Rvar_4.0 coding sequences (GCA_001949185.1) and mapped to UniProt via the EMBL cross-reference. The *R. varieornatus* dark-core set consists of the 1,316 distinct best *R. varieornatus* hits of the conserved dark core. The GEO record designates the three libraries per timepoint as technical replicates. Therefore, the series was treated descriptively and no p value is reported from it. Genes with fewer than 10 reads summed over the 27 libraries were removed. Each timepoint was compared with the three controls by PyDESeq2 (design ∼timepoint, Wald test). These calls only rank genes by response.

### TRID1 homologs

The radiation-induced disordered protein TRID1 (GWHPDUDB009117) was described in *H. henanensis*^12^. The *H. henanensis* expression data were not re-analysed here. Its homologs in *H. exemplaris* were identified by MMseqs2^40^ search against the *H. henanensis* proteome and cross-referenced to the conserved dark core. Their per-dose log2 fold changes and standard errors (**Fig. 4c**) come from the single *H. exemplaris* fit over all 12 libraries. The *R. varieornatus* ortholog A0A1D1UWK7 was followed over the pulse-chase with the per-timepoint fits above (**Supplementary Figure 7e**). Prion-like domains in TRID1 and its homologs (**Supplementary Figure 7d**) were called with the PLAAC re-implementation in sparrow (default parameters).

### Developmental expression

Developmental dynamics used GSE94295 (egg days 1 to 5 and juvenile days 1 to 7, three replicates per stage). Reads were quantified by Salmon^54^ v2.3.1 (k = 31 index of the 20,860 *H. exemplaris* coding sequences of WGS MTYJ01) and aggregated to BV898 genes. Per-gene developmental dynamic range was defined as the difference between the maximum and minimum stage-mean log2 counts per million (CPM), computed for genes whose highest stage mean of log2(CPM + 1) exceeds 1. The conserved dark core was compared with the other genes, and the candidates with the rest of the dark core and with the other genes, by two-sided Mann-Whitney U tests. The stage means are shown with their standard error over the three libraries (**Fig. 4d**).

### Desiccation and bleomycin

Desiccation (GSE94295) and bleomycin (GSE253470) responses were analysed from the count tables deposited with the GEO records. For desiccation, kallisto estimated counts for the bHd gene models of 12 *H. exemplaris* libraries (active and tun state, three each in two sequencing batches) were fitted with design ∼batch + condition (tun against active). For bleomycin, featureCounts counts for the BV898 genes of 12 libraries (untreated control and 10 µg/mL, 100 µg/mL and 1 mg/mL bleomycin, three biological replicates each) were fitted with design ∼condition (all bleomycin libraries against control). Induction was called as above. UniProt accessions were linked to BV898 genes through the UniProt ORF names (1,814 of the 1,898 conserved-dark-core proteins and 37 of the 39 candidates). Accessions were linked to bHd gene models by MMseqs2 search against the translated bHd coding sequences (947 core proteins and 19 candidates). The bHd coding sequences are available only for bHd00001 to bHd07112. One conserved-dark-core protein, P0CU47, has two BV898 loci (BV898_09037 and BV898_09038). The group-induction test uses both, and the other analyses of BV898 genes use one locus per protein (BV898_09038 for P0CU47).

### Protein language model function transfer

ESM-2^21,22^ (esm2_t33_650M_UR50D, 1,280-dimensional, layer 33, averaged over residues; sequences truncated to the first 1,022 residues) embeddings were computed for the conserved dark core and the annotated tardigrade proteins (reference). Gene Ontology^55^ terms were transferred by k-nearest-neighbour (k = 15, cosine similarity, neighbours weighted by similarity) in embedding space. Terms above a neighbour agreement confidence of 0.30 were retained. Precision was benchmarked on a held-out set of 1,000 randomly chosen annotated proteins (**Supplementary Note 1**) and against a shuffled-label decoy control.

### Statistics and reproducibility

Analysis was performed on available data and sample sizes are those of the public datasets. Directional over-representation tests, in which the hypothesis is enrichment of a defined gene set among induced genes, are one-sided Fisher exact tests (equivalent to the hypergeometric upper tail). Overlap tests between induced sets, membrane-topology comparisons, dose-specific enrichment tests and group comparisons are two-sided. Group comparisons are two-sided Mann-Whitney U unless stated. Multiple stressors were treated as independent experiments rather than pooled or treated as biological replicates of one another. Exact test statistics and p values are reported in the figure legends and Supplementary Tables. For the group-induction analysis (**Supplementary Table 3**), each stressor/condition was tested by a two-sided Fisher exact test of the higher- versus lower-disorder 2×2 induction table. The p values were corrected across the five conditions by the Benjamini-Hochberg procedure (reported as q values). For desiccation, where several proteins can map to one bHd gene model, each gene model with a reported adjusted p value was counted once, in the group of the proteins mapping to it. The 14 gene models mapped by proteins of both groups were left out (**Supplementary Note 1**).

Software versions: kallisto 0.52.0, Salmon 2.3.1, PyDESeq2 0.5.4, scipy^56^ 1.17.1, statsmodels 0.14.6, MMseqs2 18-8cc5c, Foldseek 10-941cd33, Folddisco 2-9375a2d, fpocket 4.2.3, Boltz-2 2.2.1, metapredict 3.0.2 and scikit-learn 1.9.0 (Gaussian mixture). Versions of the remaining tools are listed in the repository (TOOLS.md and the environment files). Random seeds were fixed where stochastic (PyDESeq2 is deterministic given inputs).

## Data availability

All datasets analysed are publicly available: *H. exemplaris* proteome, UniProt UP000192578; *R. varieornatus*, UP000186922; *P. metropolitanus*, NCBI GCF_019649055.1; *H. henanensis*, NGDC GWHDUDB00000000 (BioProject PRJCA019664); *E. testudo* genome assembly and gene models, figshare doi:10.6084/m9.figshare.13060634.v1; protein structures, AlphaFold Protein Structure Database (v6); RNA-seq, Gene Expression Omnibus GSE94295 (desiccation), GSE253470 (bleomycin) and GSE240501 (*H. exemplaris* ionizing-radiation dose series), and GSE166661/SRP306097 (*R. varieornatus* 500 Gy gamma pulse-chase); proteomics, PRIDE PXD047724. GSE94295 is deposited under the pre-2018 species name *Hypsibius dujardini* (strain Z151, since redescribed as *H. exemplaris*) and also contains *R. varieornatus* libraries; only the *H. exemplaris* (nHd/BV898) samples were used here.

## Code availability

Analysis code and processed source tables will be released in a GitHub repository (www.github.com/PavelBarahtjan/tardigrade-dark-proteome) with a citable DOI on acceptance; during review, the repository is available to editors and reviewers through a private Figshare link.

## Acknowledgements

G.D.A. is supported by the Swiss Cancer League (KFS-4999-02-2020), the EPFL institutional fund, the Kristian Gerhard Jebsen Foundation, and the Swiss National Science Foundation (310030_184926). K.A. is supported by KAKENHI Grant-in-Aid for Transformative Research Areas (A) from the Japan Society for the Promotion of Science (JSPS, grant Number 21H05279), Joint Research by Exploratory Research Center on Life and Living Systems (ExCELLS program Nos. 19-501 and 22EXC601) and partly by research funds from the Yamagata Prefectural Government and Tsuruoka City, Japan. P.B. is a JSPS International Research Fellow (Postdoctoral Fellowships for Research in Japan (Standard)). P.B. thanks Dr. Karen Tessmer for her support and scientific discussions.

## Author contributions

P.B. conceived the study, performed all analyses, and wrote the manuscript. G.D.A. and K.A. supervised the study and wrote and edited the manuscript.

## Competing interests

The authors declare no competing interests.

## Use of AI and AI-assisted technologies

During the preparation of this work the authors used large language model-based AI assistants Anthropic (Claude Science) using Opus 5.5/Fable 5.2 and OpenAI (Codex) using GPT-6.2 Sol models to assist with code generation and functional assessment for the bioinformatic analyses, statistical checking, and grammar checking of the manuscript. All analyses were designed, run, and verified by the authors against the primary data, and the authors reviewed and edited all AI-assisted output and take full responsibility for the content of the publication.

## Supplementary Figures

**Supplementary Figure 1.**
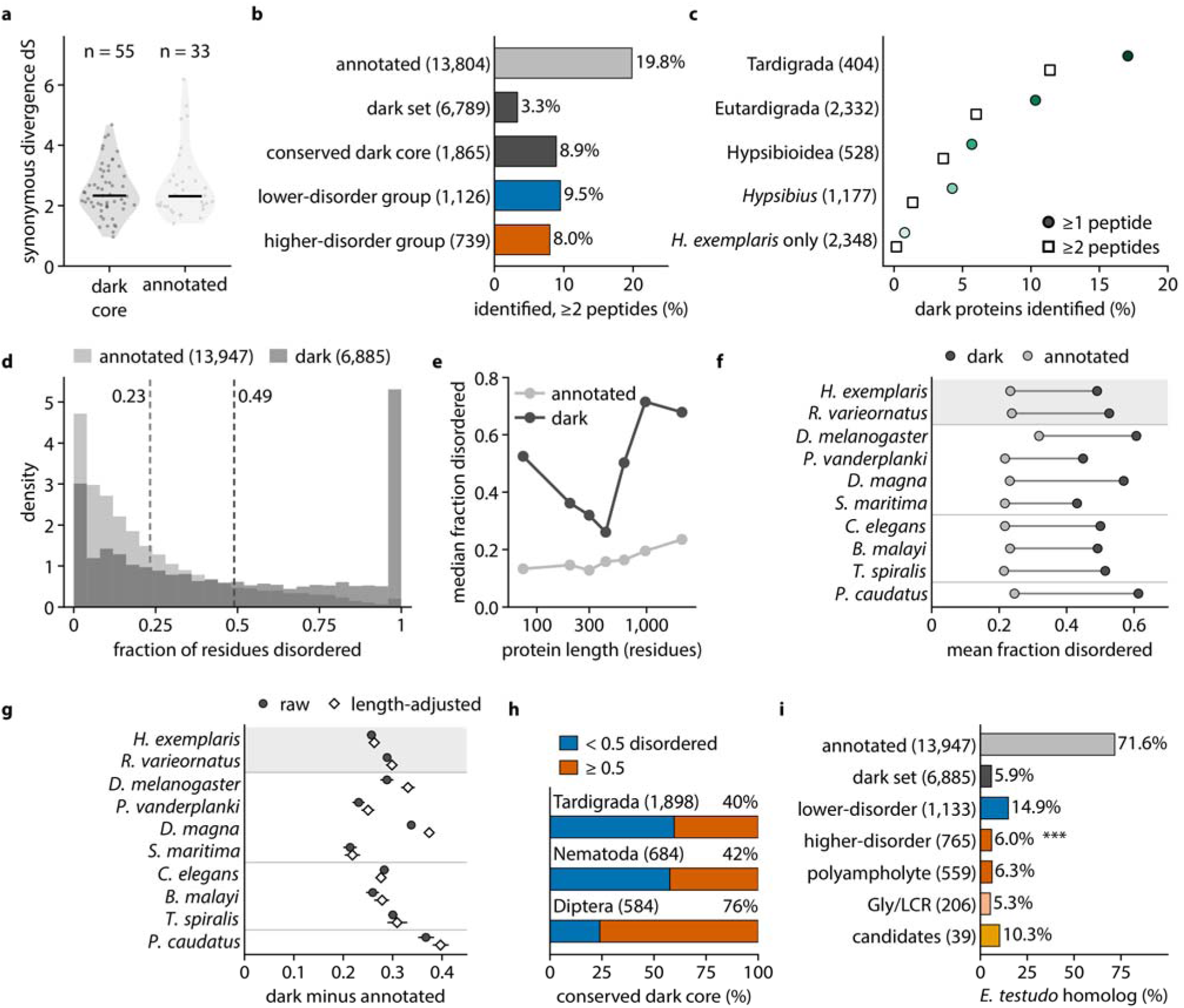
Part of the dark set is detected by mass spectrometry, and dark proteins are more disordered than annotated proteins in ten ecdysozoan proteomes. a, Synonymous divergence dS of the strict reciprocal-best-hit pairs with a finite corrected value: 55 of the 200 conserved-dark-core pairs (median 2.33) and 33 of the 200 annotated pairs (median 2.31). b, Proteins identified in PRIDE PXD047724 by at least two distinct peptides, among proteins with at least one unique tryptic peptide. Annotated proteins, n = 13,804; dark set, 6,789; conserved dark core, 1,865; its lower- and higher-disorder groups, 1,126 and 739. c, Detection of dark proteins by conservation tier of the five-tier ladder (Fig. 1a) at the one-peptide and two-peptide criteria. Logistic regression of two-peptide detection on tier, with the number of unique tryptic peptides, length and disorder as covariates: odds ratio 2.27 per tier, p = 3.8×10^-27^. d, Disordered fraction per protein (metapredict) for the dark set (n = 6,885) and annotated proteins (n = 13,947). Dashed lines, means (two-sided Mann-Whitney p < 10^-300^). e, Median disordered fraction in seven length bins (Methods). Points at bin midpoints; 3 dark and 56 annotated proteins longer than 3,000 residues are not shown. f, Mean disordered fraction of dark and annotated proteins in ten ecdysozoan reference proteomes (Methods). Shaded, the two tardigrades; lines separate Tardigrada, Arthropoda, Nematoda and Priapulida. g, Dark minus annotated mean disordered fraction, raw (filled circles) and adjusted for length (open diamonds), with 95% bootstrap intervals (2,000 draws). h, Share of the conserved dark core with at least half of its residues disordered for *H. exemplaris* with *R. varieornatus* (n = 1,898). Core analogues were defined in the same way for *C. elegans* with *B. malayi* (684) and *D. melanogaster* with *P. vanderplanki* (584). i, Proteins with a homolog in the heterotardigrade *E. testudo* (Methods). Asterisks, two-sided Fisher BH q for the higher- versus the lower-disorder group (odds ratio 0.36, q = 1.0×10^-9^). The candidates do not differ from the rest of the lower-disorder group (q = 0.62).

**Supplementary Figure 2.**
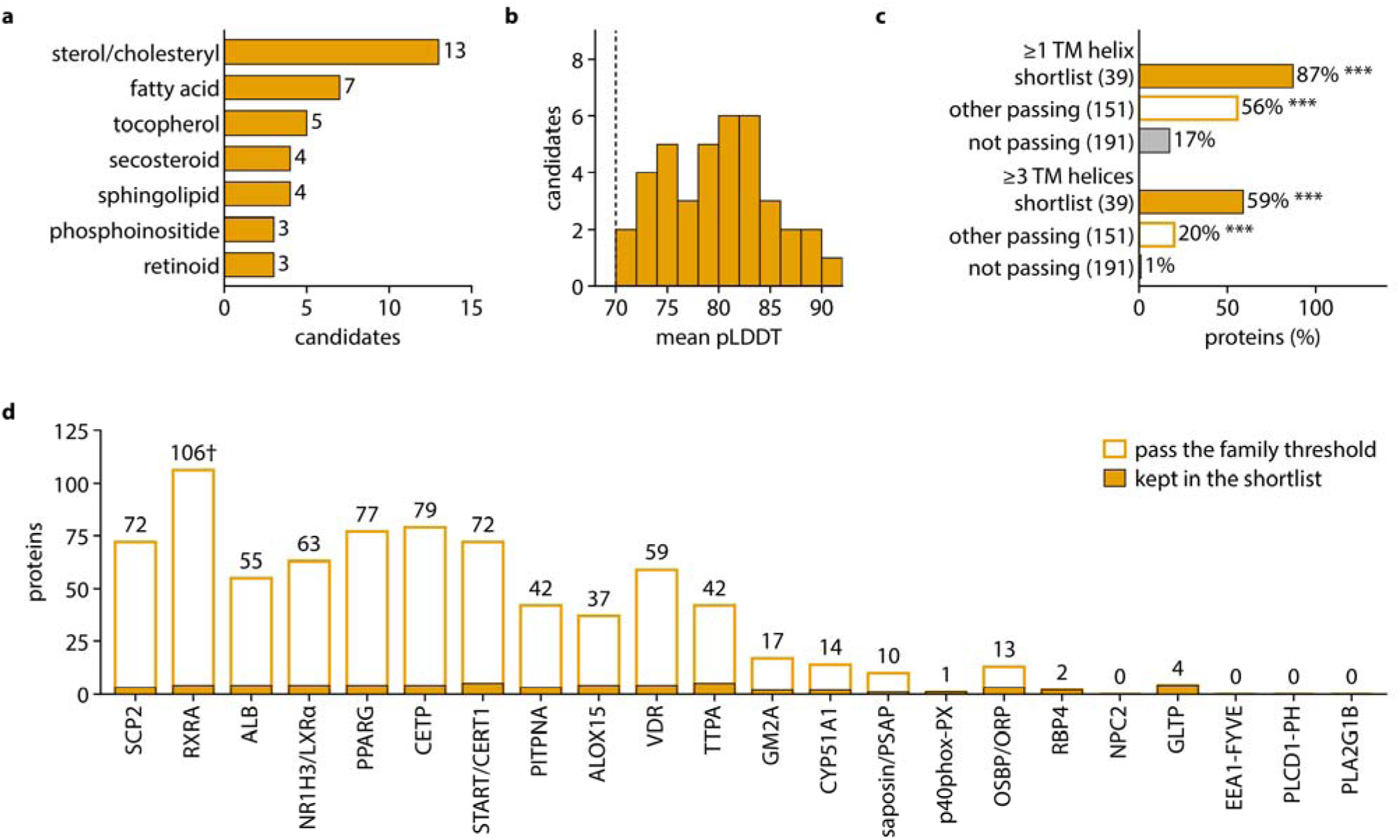
The 39 candidates span seven lipid chemistries, and transmembrane enrichment extends to the full threshold-positive set. a, The 39 candidates grouped by the broad lipid chemistry of their motif family (**Supplementary Table 2**). Sterol/cholesteryl 13, fatty acid 7, tocopherol 5, secosteroid 4, sphingolipid 4, phosphoinositide 3 and retinoid 3. b, Mean pLDDT of the 39 candidate AlphaFold models (70.6 to 90.0, median 80.0). Dashed line, pLDDT 70. c, Proteins with at least one and at least three predicted transmembrane helices among the 39 shortlisted candidates, the 151 other threshold-positive proteins (every stored match above a recovered family’s threshold at pLDDT ≥ 70) and the 191 high-confidence screened models that pass no family threshold. At least one helix in 87%, 56% and 17%, and at least three in 59%, 20% and 1% (asterisks, two-sided Fisher BH q against the 191, all q < 0.001). Odds ratios of the 151 other threshold-positive proteins: 6.0 and 23.4. d, Proteins passing each recovered family’s threshold (open) and those kept in the shortlist (filled). Families are ordered by motif z; a protein can pass several families. RXRA reached the 200-match storage limit, so its count is a lower bound (dagger).

**Supplementary Figure 3.**
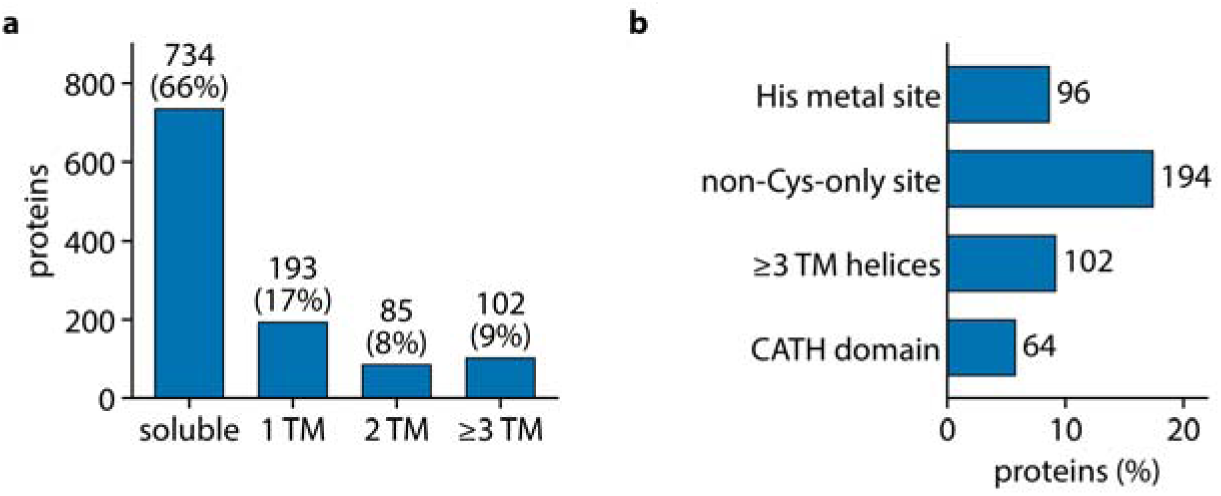
One third of the models of the lower-disorder group have a predicted transmembrane helix. a, Predicted transmembrane topology of the lower-disorder conserved dark core (n = 1,114 models). Of these, 734 are soluble, 193 have one, 85 have two and 102 have three or more transmembrane helices. Thus, 34% have at least one transmembrane helix and 9% have at least three. b, Proteins of the same set with a His-containing metal-coordination geometry (96), a non-Cys-only candidate site (194), polytopic topology (102) and a confident CATH50 domain assignment (64). A confident assignment has at least one hit with TM-score ≥ 0.5 normalized by query length and probability ≥ 0.9.

**Supplementary Figure 4.**
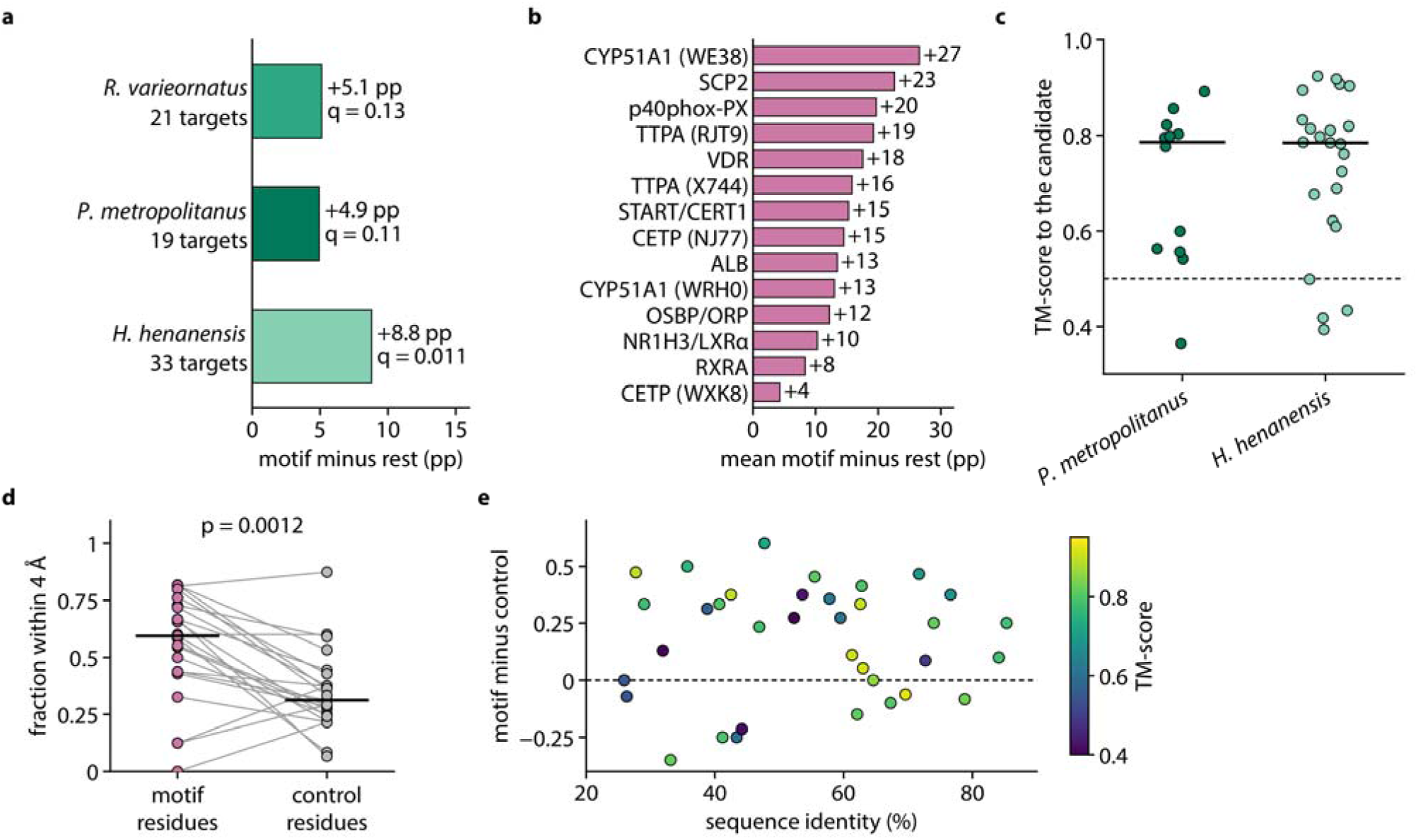
Motif residues tend to be more conserved than the rest of the protein and lie closer to the ortholog backbone than control residues. a, Mean sequence identity of the motif residues minus that of the rest of the protein, per species (*R. varieornatus*, *P. metropolitanus*, *H. henanensis*), after averaging within each one-way best-hit target. Target means +5.1, +4.9 and +8.8 pp (BH q = 0.13, 0.11 and 0.011; 21, 19 and 33 unique one-way best-hit targets). b, The fourteen candidates whose pockets conserve above background in every species in which an ortholog was recovered (mean Δ identity across the species measured; all fourteen in all three species). The largest values are those of CYP51A1 (+27 pp) and SCP2 (+23 pp). The fourteen queries correspond to 10, 11 and 14 unique best-hit targets in *R. varieornatus*, *P. metropolitanus* and *H. henanensis*. c, TM-score of each folded ortholog to its *H. exemplaris* candidate, by species, restricted to reciprocal-best-hit orthologs only (median 0.78; 30 of 35 pairs at TM-score ≥ 0.5). d, After superposition, the fraction of pocket residues within 4 Å of the ortholog backbone versus a size-matched non-pocket control. Values are aggregated to one per *H. exemplaris* protein: median 0.59 versus 0.31 across 23 proteins, 18 of 23 in the predicted direction and one tie (two-sided paired Wilcoxon p = 1.2×10⁻³). e, Pocket-minus-control alignment versus sequence identity, coloured by TM-score, across the reciprocal-best-hit ortholog set (n = 35; median sequence identity 55.5%).

**Supplementary Figure 5.**
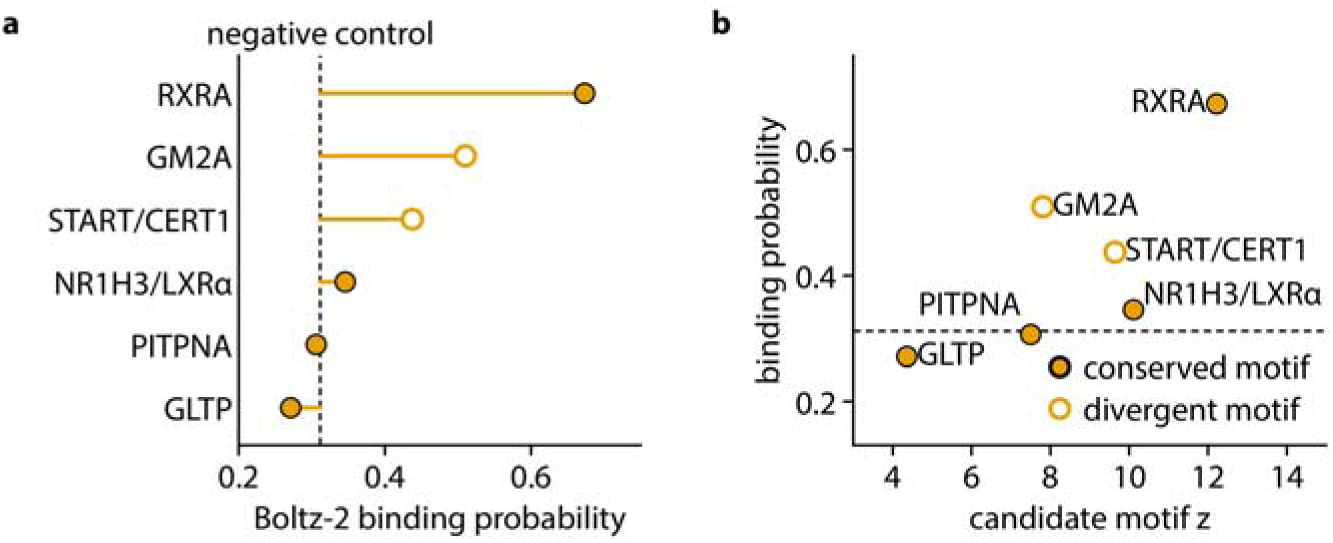
Four of six candidates exceed the mismatched-lipid control in Boltz-2 co-folding. a, Boltz-2 binding probability for six candidate lipid complexes relative to a mismatched negative control. Dashed line, control (0.31). Four candidates outscore the control, with RXRA and GM2A scoring highest. b, Binding probability versus the candidate-specific motif z-score, derived from that candidate’s IDF and its family decoy distribution. By contrast, Fig. 2b shows the best dark-set match per family. Structural motif score and predicted binding are shown descriptively for these six predictions. No inferential correlation was tested (n = 6), though higher-z candidates tend to have a higher predicted binding probability. Filled markers, motifs of the conserved class; open markers, motifs of the divergent class (as in Fig. 2f; Methods).

**Supplementary Figure 6.**
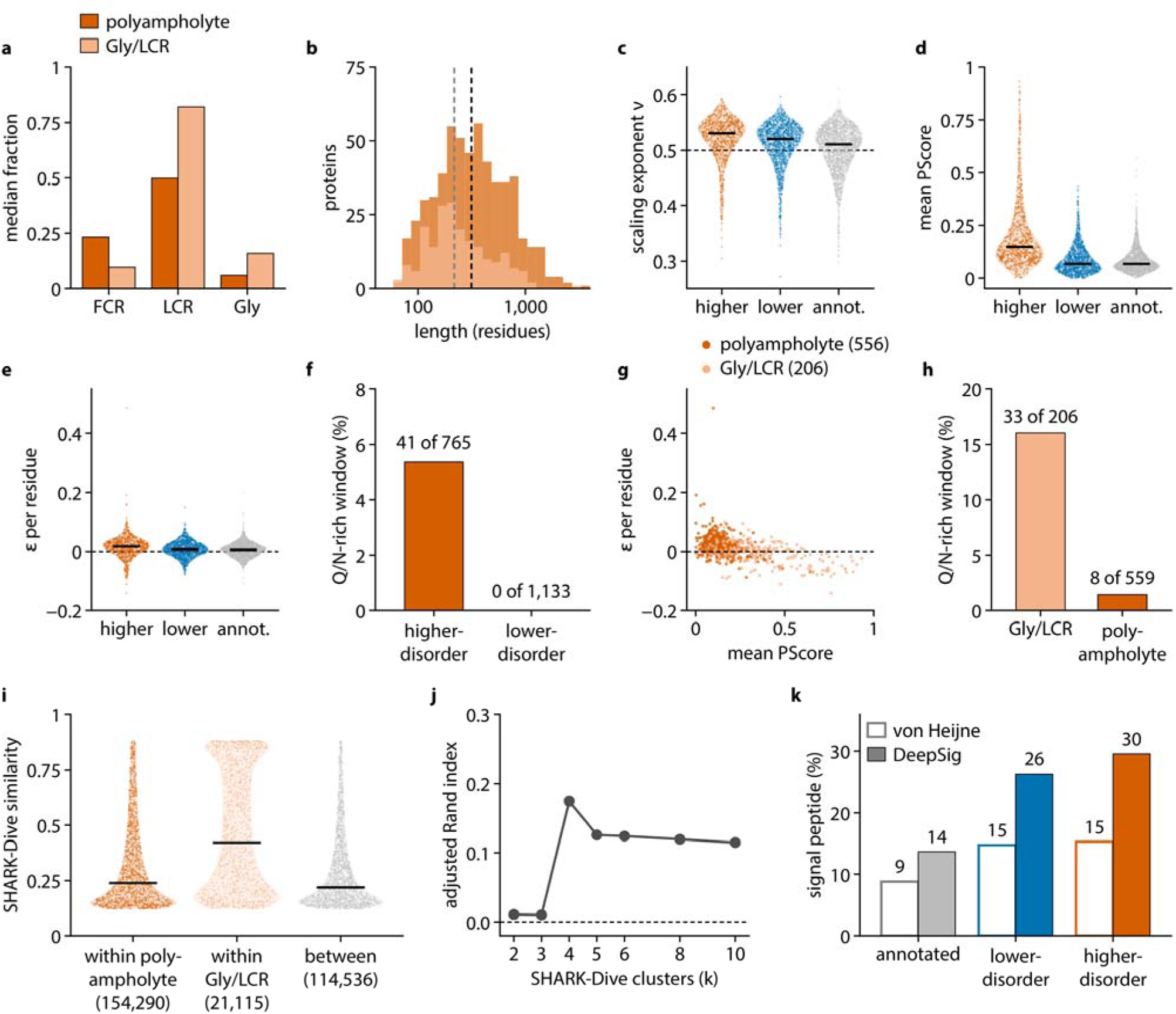
The two classes of the higher-disorder group differ in composition and predicted biophysical properties. a, Median composition of the two classes. Polyampholyte versus Gly/LCR class: FCR 0.23 versus 0.10, glycine fraction 0.06 versus 0.16, low-complexity fraction 0.50 versus 0.82. b, Protein length by class (log axis; dashed lines, medians). c–e, ALBATROSS scaling exponent ν, mean PScore and FINCHES self-interaction per residue for the higher-disorder group (762 of 765 scored), the lower-disorder group (1,133) and 1,500 annotated background proteins. Lines, medians. c, Median ν 0.53 versus 0.52 and 0.51 (against the lower-disorder group, Cliff’s δ = 0.17, rank-ANCOVA p = 6×10⁻¹²). d, PScore π-π contact propensity. Medians 0.147 versus 0.068 and 0.068 (Cliff’s δ = 0.57 against the lower-disorder group, rank-ANCOVA p = 1×10^-113^). e, FINCHES homotypic self-interaction parameter ε per residue (negative values are net attractive; medians 0.017, 0.007 and 0.005). f, Proteins with a Q/N-rich window (Methods): 41 of 765 higher-disorder (5.4%) and 0 of 1,133 lower-disorder proteins (two-sided Fisher p = 3×10^-17^). g, Mean PScore against FINCHES self-interaction per residue for the two classes (the 762 scored proteins). h, The same window by class: 33 of 206 Gly/LCR (16.0%) and 8 of 559 polyampholyte-class proteins (1.4%; Fisher p = 2.5×10^-13^). i, SHARK-Dive alignment-free similarity of all 289,941 pairs within and between the classes. Violins; points, 1,500 randomly drawn pairs per class; lines, medians. Medians: within a class 0.25, between classes 0.22 (Cliff’s δ = 0.10); within the Gly/LCR class 0.42, within the polyampholyte class 0.24. j, Adjusted Rand index between average-linkage clustering of the SHARK-Dive similarities and the class split, for 2 to 10 clusters (Methods). k, Signal-peptide-positive fraction under two predictors, a von Heijne-type rule score (open) and DeepSig (filled). Two-sided Fisher tests with DeepSig: higher-disorder group against annotated proteins, odds ratio 2.65, p = 3×10^−27^; higher- against lower-disorder group, odds ratio 1.17, p = 0.13. Agreement of the two predictors within the higher-disorder group: odds ratio 8.2, p = 3×10^-23^.

**Supplementary Figure 7.**
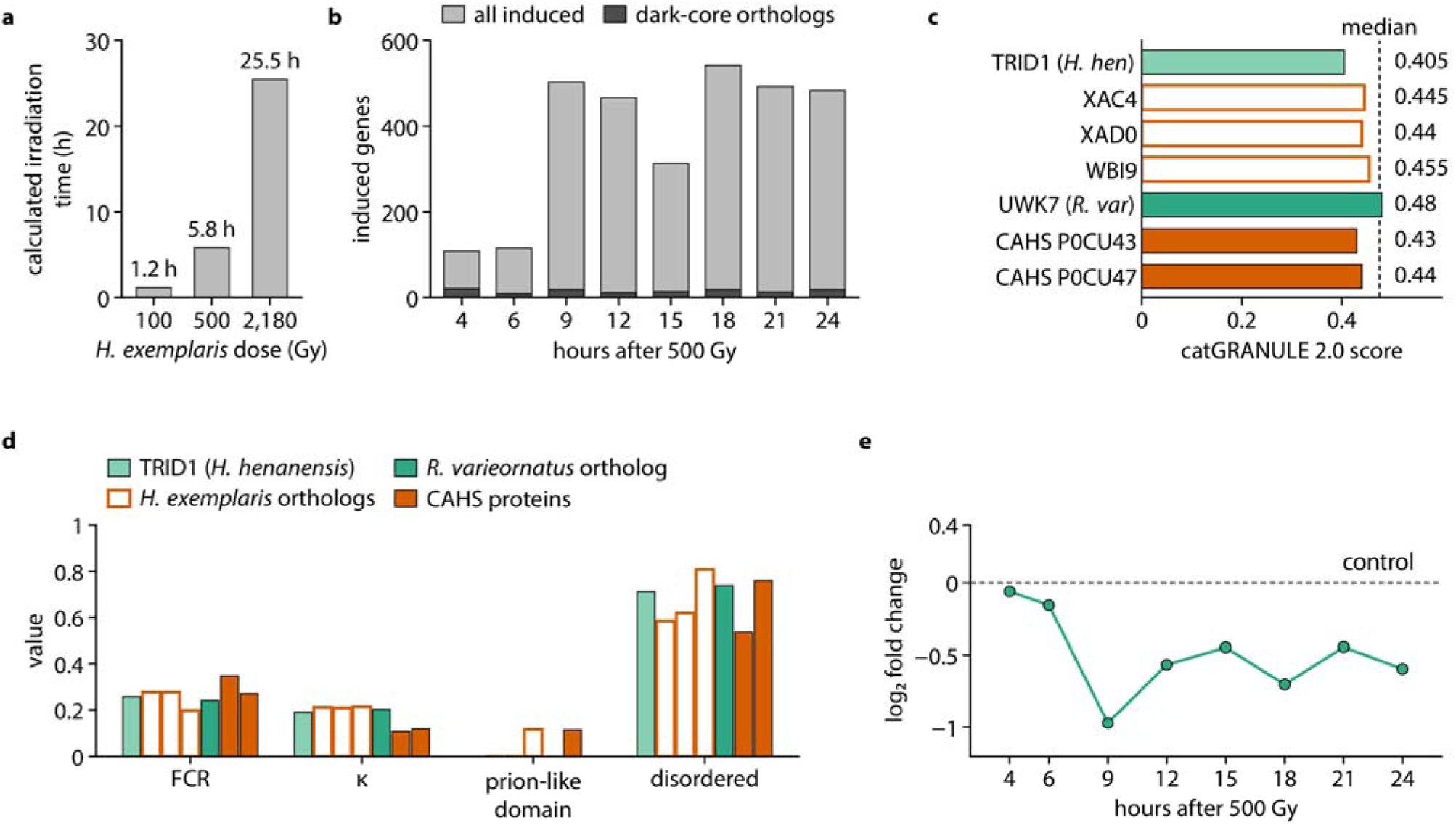
Dose is confounded with exposure duration, and sequence predictors do not single out TRID1. a, In *H. exemplaris*, dose is confounded with exposure duration. The panel shows the irradiation time calculated from the reported dose rate of 1.4251 Gy per minute (1.2 h for 100 Gy, 5.8 h for 500 Gy and 25.5 h for 2,180 Gy). The source study describes the 100 Gy and 2,180 Gy doses as delivered over one hour and over approximately 24 hours. b, In *R. varieornatus*, genes induced at each timepoint (padj < 0.05 and log2 fold change > 1, each timepoint against the three controls) and the dark-core orthologs among them. Induced genes: 109 and 116 at 4 and 6 h and 314 to 543 from 9 h, with 9 to 21 dark-core orthologs at every timepoint. Technical replicates only, so shown descriptively (no inferential test). c, catGRANULE 2.0 liquid-liquid phase-separation scores of TRID1 (*H. henanensis*), its *H. exemplaris* and *R. varieornatus* homologs and two CAHS proteins. Dashed line, median of the 762 scored higher-disorder proteins (0.475). d, Charge and disorder descriptors of the same proteins (FCR, κ, fraction of the sequence in prion-like domains called by PLAAC, fraction disordered). TRID1 is similar to its *H. exemplaris* homologs (FCR 0.258 versus 0.197 to 0.277; κ 0.190 versus 0.208 to 0.214; fraction disordered 0.712 versus 0.585 to 0.808). PLAAC finds no prion-like domain in TRID1, A0A1W0XAD0, A0A1W0XAC4 or the *R. varieornatus* ortholog A0A1D1UWK7. e, Log2 fold change of the *R. varieornatus* TRID1 ortholog A0A1D1UWK7 at each of the eight timepoints against the controls (PyDESeq2, same fits as b; descriptive, no interval). The ortholog is never induced (−0.06 and −0.16 at 4 and 6 h, −0.97 at 9 h and −0.70 to −0.44 from 12 to 24 h).

**Supplementary Figure 8.**
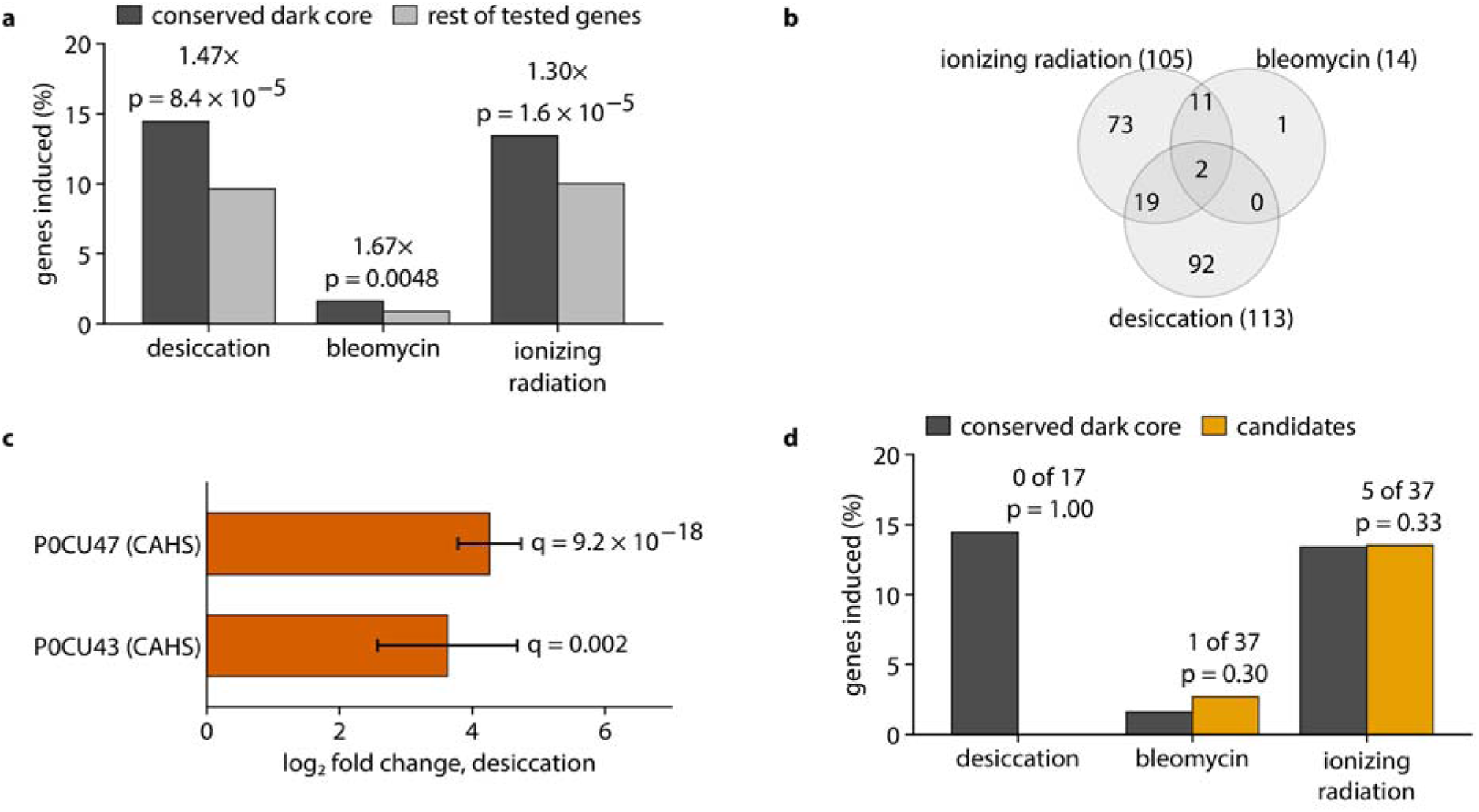
The conserved dark core is over-represented among stress-induced genes, and most bleomycin-induced dark-core genes are also radiation-induced. a, The conserved dark core is over-represented among stress-induced genes under desiccation (1.47×, p = 8.42×10^-5^), bleomycin (1.67×, p = 4.80×10^-3^) and ionizing radiation (1.30×, p = 1.58×10^-5^). Folds are relative to all tested genes; grey bars, the rest of the tested genes. The p values are from one-sided Fisher exact tests of directional over-representation of the conserved dark core against the rest of the tested genes (Methods). The overlap tests in b are two-sided. b, Overlap of the induced sets among the 804 conserved-dark-core proteins with a gene tested in all three experiments. The two genotoxic treatments share 13 proteins (1.8 expected; two-sided Fisher p = 2.0×10^-11^). The radiation-desiccation overlap (21 proteins, 14.8 expected; p = 0.07) and the bleomycin-desiccation overlap (2 proteins, 2.0 expected; p = 1.0) do not differ from chance. c, As a positive control, desiccation log2 fold change (error bars, standard error) of the CAHS gene models. The gene models bHd02926 (P0CU47; q = 9.2×10^-18^) and bHd01486 (P0CU43; q = 2.0×10^-3^) are induced in the genome-wide test. The third CAHS gene model, bHd04182, to which P0CU45, P0CU46 and P0CU50 map, is not shown and is not induced (log2 fold change 1.36, q = 0.11). d, Percentage of genes induced for the conserved dark core and for the candidates mapped to each experiment’s gene models. The candidates are not over-represented among induced genes (0 of 17 under desiccation, 1 of 37 under bleomycin and 5 of 37 under radiation; one-sided Fisher p = 1.00, 0.30 and 0.33 against the rest of the tested genes).

**Supplementary Figure 9.**
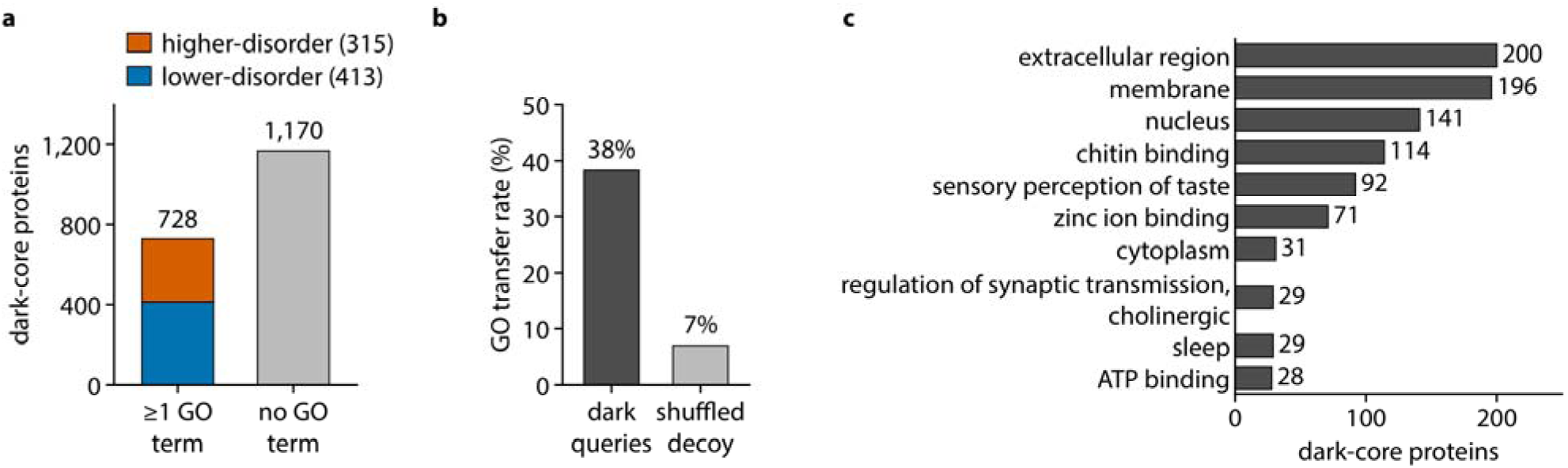
Protein language model embeddings transfer a GO term to 38% of the conserved dark core. a, ESM-2 function transfer over the conserved dark core (n = 1,898). In total, 728 proteins (38%) receive ≥1 GO term, 413 in the lower-disorder group and 315 in the higher-disorder group. b, The transfer rate is 5.5× that of shuffled-label decoys (38% versus 7%). c, The ten most frequently transferred GO terms, led by extracellular region (200 proteins), membrane (196), nucleus (141) and chitin binding (114).

## Supplementary Tables

**Supplementary Table 1.** The 27-family lipid-binding pocket atlas and its recovery in the tardigrade dark set. Each row is one lipid-binding protein family used to build the structural-motif atlas, chosen to span the structural and chemical diversity of lipid handling across intracellular lipid-binding proteins, acyl-CoA binders, nuclear-receptor ligand-binding domains, lipid-transfer domains, phosphoinositide-recognition modules, sphingolipid-handling proteins and lipid-metabolizing enzymes. For each family a discontinuous pocket motif was defined from the residues within 4.5 Å of the ligand in one ligand-bound (holo) experimental structure (PDB accession shown; human for 22 of the 27 families, otherwise rabbit 1LOX, yeast 1ZHZ, bovine 2HKA, rat 1MAI and mouse 2Q9S), transferred to the AlphaFold model of the reference protein (human for 26 of the 27; yeast Osh4 for OSBP/ORP) by residue-numbering offset with an alignment-based fallback, and searched with Folddisco against the 1,114 AlphaFold models of the lower-disorder group. z is the enrichment of the best dark-set match over size-matched random residue constellations drawn from the same reference structure; q < 0.05 (Benjamini-Hochberg, 1,000-draw decoy null) counts as recovered. Of the 27 motifs, 22 are recovered; the five that do not clear the null (CRABP2, PTGDS, AKR1C3, ACBP/DBI, FABP4) are shown for completeness. n res is the number of residues in the pocket constellation. Ligand is the bound molecule from which the pocket was defined; Lipid class is the atlas label of the family. The ligand is a synthetic agonist in 1MVC, 1UHL and 2P54, an inhibitor or substrate analogue in 1LOX and 1KVO, and the detergent Triton X-100 in 1IKT and 1OIZ. For GLTP the pocket was defined from the acyl chain of the bound galactosylceramide. Four human holo structures are of a protein other than the one that names the family. The pockets of PPARα (2P54) and AKR1C2 (1J96) were transferred to the AlphaFold models of PPARγ and AKR1C3. PLA2G2A (1KVO) and the SCP2-like domain of HSD17B4 (1IKT) are also the reference proteins. PAF, platelet-activating factor.

| **Family** | **Lipid class** | **Fold** | **Holo PDB** | **Ligand** | **n res** | **z vs decoy** | **q (BH)** | **Recovered** |
|---|---|---|---|---|---|---|---|---|
| SCP2 | sterol | SCP2 fold | 1IKT | Triton X-100 | 18 | 12.6 | 0.001 | **Yes** |
| RXRA | retinoid | nuclear receptor LBD | 1MVC | BMS 649 | 23 | 12.5 | 0.001 | **Yes** |
| ALB | fatty acid | albumin | 1E7H | palmitic acid | 21 | 12.3 | 0.001 | **Yes** |
| NR1H3/LXRα | oxysterol | nuclear receptor LBD | 1UHL | T-0901317 | 18 | 10.1 | 0.001 | **Yes** |
| PPARG | fatty acid | nuclear receptor LBD | 2P54 | GW735 | 29 | 9.8 | 0.001 | **Yes** |
| CETP | cholesteryl ester | TULIP | 2OBD | cholesteryl oleate | 49 | 9.7 | 0.001 | **Yes** |
| START/CERT1 | ceramide | START domain | 2E3P | C16-ceramide | 29 | 9.6 | 0.001 | **Yes** |
| PITPNA | phosphatidylinositol | PITP/START-like | 1UW5 | phosphatidylinositol | 28 | 9.3 | 0.001 | **Yes** |
| ALOX15 | arachidonate | lipoxygenase | 1LOX | inhibitor | 19 | 9.1 | 0.001 | **Yes** |
| VDR | secosteroid | nuclear receptor LBD | 1DB1 | calcitriol | 25 | 8.6 | 0.001 | **Yes** |
| TTPA | tocopherol | CRAL-TRIO | 1OIZ | Triton X-100 fragment | 33 | 8.0 | 0.001 | **Yes** |
| GM2A | ganglioside | GM2A/ML | 1TJJ | lyso-PAF | 25 | 7.8 | 0.001 | **Yes** |
| CYP51A1 | lanosterol | cytochrome P450 | 6UEZ | lanosterol | 21 | 7.0 | 0.001 | **Yes** |
| saposin/PSAP | sphingolipid | saposin fold | 1N69 | phosphatidylethanolamine | 10 | 6.6 | 0.001 | **Yes** |
| p40phox-PX | PI3P | PX domain | 1H6H | dibutanoyl-PI3P | 8 | 6.5 | 0.001 | **Yes** |
| OSBP/ORP | oxysterol/PI4P | OSBP-related (β-barrel lid) | 1ZHZ | ergosterol | 25 | 5.8 | 0.001 | **Yes** |
| RBP4 | retinol | calyx β-barrel | 1RBP | retinol | 21 | 4.4 | 0.003 | **Yes** |
| NPC2 | cholesterol | ML domain | 2HKA | cholesterol sulfate | 22 | 4.4 | 0.001 | **Yes** |
| GLTP | glycosphingolipid | GLTP fold | 2EUK | 24:1 galactosylceramide | 22 | 4.4 | 0.001 | **Yes** |
| EEA1-FYVE | PI3P | FYVE domain | 1JOC | inositol 1,3-bisphosphate | 8 | 3.3 | 0.003 | **Yes** |
| PLCD1-PH | PIP2 headgroup | PH domain | 1MAI | inositol 1,4,5-trisphosphate | 10 | 3.0 | 0.018 | **Yes** |
| PLA2G1B | phospholipid | secreted PLA2 | 1KVO | substrate analogue | 20 | 2.3 | 0.029 | **Yes** |
| CRABP2 | retinoic acid | calyx β-barrel (iLBP) | 1CBS | all-trans-retinoic acid | 20 | 1.1 | 0.166 | **No** |
| PTGDS | prostaglandin | calyx β-barrel (lipocalin) | 3O2Y | oleic acid | 13 | 1.0 | 0.166 | **No** |
| AKR1C3 | steroid | aldo-keto reductase (TIM) | 1J96 | testosterone | 11 | 0.9 | 0.193 | **No** |
| ACBP/DBI | acyl-CoA | 4-helix bundle | 2CB8 | myristoyl-CoA | 17 | 0.2 | 0.359 | **No** |
| FABP4 | fatty acid | calyx β-barrel | 2Q9S | linoleic acid | 17 | 0.0 | 0.433 | **No** |

**Supplementary Table 2.** The 39 candidate lipid-pocket-like-motif proteins of the conserved dark core. Each row is one shortlisted candidate (Folddisco motif IDF above the per-family decoy threshold (family maximum versus a mean + 3 standard deviations (SD) random-residue null; family-level BH-controlled, not a per-protein FDR); AlphaFold pLDDT ≥ 70). Top motif family and lipid class are the representative retained motif family and representative retained lipid class (the highest-IDF match among the retained top-five records, not the global best across every stored above-threshold hit); N motif families counts the atlas families this protein carries among the shortlist’s retained hits; because the shortlist keeps only the top-ranked hits per family, the full screened set assigns more families per protein. Disorder fraction is the metapredict-based disordered residue fraction; Dark core tier is the assignment tier from the reciprocal MMseqs2 dark-set search, how each candidate entered the conserved dark core: strict reciprocal-best-hit (10 candidates) or one-way homolog (29). This dark-set tier is a different quantity from the genome-wide reciprocal-best-hit pairs used for the dN analysis (Fig. 1b, Methods), for which the same 10 candidates have a genome-wide reciprocal best hit: 9 are the candidate rows of the dN analysis (Fig. 1b; **Supplementary Table 4**), the tenth, A0A1W0X1B3, was drawn into the conserved-dark-core sample, and the other 29 candidates have no dN value; the two tiers should not be conflated. These are motif candidates, not established lipid-binding proteins (Methods).

| **#** | **UniProt** | **Top motif family** | **Top lipid class** | **N motif families** | **Motif IDF** | **pLDDT** | **Disorder frac.** | **Dark core tier** |
|---|---|---|---|---|---|---|---|---|
| **1** | A0A1W0X1E6 | p40phox-PX | PI3P | 1 | 5.2 | 90.0 | 0.18 | homolog |
| **2** | A0A1W0WZI5 | ALOX15 | arachidonate | 1 | 10.1 | 82.3 | 0.0 | homolog |
| **3** | A0A1W0XBE9 | ALOX15 | arachidonate | 1 | 9.9 | 79.8 | 0.03 | homolog |
| **4** | A0A1W0XAS8 | START/CERT1 | ceramide | 1 | 12.0 | 70.6 | 0.21 | strict-RBH |
| **5** | A0A1W0WX74 | START/CERT1 | ceramide | 1 | 11.6 | 76.3 | 0.28 | strict-RBH |
| **6** | A0A1W0WXK8 | CETP | cholesteryl ester | 4 | 30.5 | 84.0 | 0.0 | homolog |
| **7** | A0A9X6NI57 | CETP | cholesteryl ester | 3 | 29.2 | 74.4 | 0.09 | homolog |
| **8** | A0A1W0XAY2 | CETP | cholesteryl ester | 2 | 28.3 | 80.0 | 0.04 | strict-RBH |
| **9** | A0A9X6NJ77 | CETP | cholesteryl ester | 1 | 28.2 | 81.3 | 0.04 | homolog |
| **10** | A0A1W0WL50 | PPARG | fatty acid | 1 | 16.2 | 74.3 | 0.11 | strict-RBH |
| **11** | A0A1W0X144 | PPARG | fatty acid | 1 | 15.7 | 82.5 | 0.04 | homolog |
| **12** | A0A1W0X7Y8 | ALB | fatty acid | 1 | 12.2 | 75.5 | 0.0 | strict-RBH |
| **13** | A0A1W0X1B3 | ALB | fatty acid | 1 | 10.7 | 74.5 | 0.03 | strict-RBH |
| **14** | A0A9X6NC52 | ALB | fatty acid | 1 | 10.3 | 73.0 | 0.22 | homolog |
| **15** | A0A9X6NC32 | GLTP | glycosphingolipid | 1 | 14.5 | 78.7 | 0.12 | homolog |
| **16** | A0A1W0WWG8 | GLTP | glycosphingolipid | 1 | 13.5 | 79.2 | 0.07 | homolog |
| **17** | A0A1W0WE38 | CYP51A1 | lanosterol | 2 | 10.2 | 73.3 | 0.2 | strict-RBH |
| **18** | A0A1W0WRH0 | CYP51A1 | lanosterol | 1 | 8.7 | 73.7 | 0.19 | strict-RBH |
| **19** | A0A1W0WX35 | NR1H3/LXRα | oxysterol | 1 | 12.0 | 78.5 | 0.12 | homolog |
| **20** | A0A1W0X2C7 | NR1H3/LXRα | oxysterol | 1 | 12.0 | 79.5 | 0.04 | homolog |
| **21** | A0A9X6NI59 | OSBP/ORP | oxysterol/PI4P | 1 | 11.3 | 84.0 | 0.04 | homolog |
| **22** | A0A1W0X1Q4 | OSBP/ORP | oxysterol/PI4P | 1 | 10.9 | 83.0 | 0.05 | strict-RBH |
| **23** | A0A9X6RNB3 | PITPNA | phosphatidylinositol | 1 | 18.0 | 84.7 | 0.02 | homolog |
| **24** | A0A1W0WLU9 | PITPNA | phosphatidylinositol | 1 | 16.4 | 76.9 | 0.07 | homolog |
| **25** | A0A9X6NLB9 | RXRA | retinoid | 3 | 16.9 | 86.1 | 0.02 | homolog |
| **26** | A0A9X6NPG6 | RXRA | retinoid | 1 | 16.6 | 87.4 | 0.09 | homolog |
| **27** | A0A1W0X7V8 | RXRA | retinoid | 1 | 15.2 | 83.1 | 0.07 | homolog |
| **28** | A0A9X6NIT5 | VDR | secosteroid | 3 | 14.8 | 76.2 | 0.05 | homolog |
| **29** | A0A9X6RM73 | VDR | secosteroid | 1 | 14.6 | 71.3 | 0.08 | homolog |
| **30** | A0A1W0XBD5 | VDR | secosteroid | 3 | 14.4 | 80.5 | 0.08 | homolog |
| **31** | A0A9X6RLR9 | VDR | secosteroid | 2 | 14.4 | 72.6 | 0.08 | strict-RBH |
| **32** | A0A9X6RKX7 | SCP2 | sterol | 1 | 10.7 | 81.2 | 0.06 | homolog |
| **33** | A0A1W0XC30 | SCP2 | sterol | 1 | 10.1 | 82.5 | 0.0 | homolog |
| **34** | A0A1W0XBE0 | SCP2 | sterol | 1 | 9.4 | 84.7 | 0.07 | homolog |
| **35** | A0A9X6RMW8 | TTPA | tocopherol | 3 | 26.3 | 89.6 | 0.02 | homolog |
| **36** | A0A9X6NFT8 | TTPA | tocopherol | 2 | 25.1 | 75.8 | 0.14 | homolog |
| **37** | A0A9X6RJT9 | TTPA | tocopherol | 2 | 24.3 | 81.5 | 0.17 | homolog |
| **38** | A0A1W0X744 | TTPA | tocopherol | 3 | 24.0 | 88.1 | 0.08 | homolog |
| **39** | A0A1W0WQT9 | TTPA | tocopherol | 1 | 23.9 | 81.2 | 0.02 | homolog |

**Supplementary Table 3.** Stress induction of the conserved dark core resolved by disorder-defined group. For each stressor and radiation dose, the fraction of the higher-disorder group versus the lower-disorder group induced (padj < 0.05 and log2 fold change > 1), with a two-sided Fisher exact test of the difference in induction between the two groups and Benjamini-Hochberg correction across all five conditions. Preferential higher-disorder induction is significant under desiccation (odds ratio 1.98, p = 3.9×10^-3^, q = 9.7×10^-3^) and in the 500 Gy/exposure-duration condition (odds ratio 1.83, p = 1.2×10^-6^, q = 5.9×10^-6^), and is not significant at 100 or 2,180 Gy or under bleomycin. Resolving radiation by dose is necessary because pooling all doses dilutes the 500 Gy signal (pooled odds ratio 1.32, two-sided p = 0.059) and because dose is confounded with exposure duration (Methods). Counts are proteins, except under desiccation, where several proteins can map to one bHd gene model; there, each gene model is counted once, in the group of the proteins that map to it. The 14 gene models mapped by proteins of both groups are left out; assigning them all to the higher- or to the lower-disorder group gives q = 7.9×10^-3^ or 0.012. A protein counts as induced when one of its genes is induced. Each stressor’s testable universe is the detected bHd gene models for desiccation and the proteins with a detected gene for radiation and bleomycin (higher-disorder n = 269, 720 and 670; lower-disorder n = 336, 1,094 and 943 respectively); radiation counts are per dose within the 720 and 1,094 radiation-tested proteins (the pooled radiation test uses the 666 and 905 proteins tested in the pooled contrast). This differs from the three-way-testable intersection (n = 804) used for the cross-stressor overlap, so induced-gene counts are not expected to match between analyses.

| **Stressor / dose** | **Higher-disorder induced** | **Lower-disorder induced** | **Odds ratio (higher/lower)** | **Fisher p (two-sided)** | **q (BH)** |
|---|---|---|---|---|---|
| Desiccation (GSE94295), bHd gene models | 53/269 (20%) | 37/336 (11%) | 1.98 | 3.88×10<sup>−3</sup> | 9.69×10<sup>−3</sup> |
| Ionizing radiation, 100 Gy | 58/720 (8%) | 77/1,094 (7%) | 1.16 | 0.4646 | 0.5808 |
| Ionizing radiation, 500 Gy | 166/720 (23%) | 154/1,094 (14%) | 1.83 | 1.18×10□□ | 5.88×10□□ |
| Ionizing radiation, 2,180 Gy | 93/720 (13%) | 120/1,094 (11%) | 1.20 | 0.2329 | 0.3882 |
| Bleomycin (GSE253470) | 13/670 (2%) | 15/943 (2%) | 1.22 | 0.6996 | 0.6996 |

**Supplementary Table 4.** The nine conserved dark-core lipid-pocket-motif candidates with a unique strict reciprocal-best-hit (RBH) orthology proxy in *R. varieornatus*, and their per-pair dN. These are the candidate pairs included in the strict-RBH dN analysis (Fig. 1b); dS is saturated at this divergence (no finite value for any of the nine candidate pairs), so dN is reported as relative pairwise divergence only. Of the other 30 candidates, 29 have no genome-wide reciprocal best hit and therefore no dN value. The tenth candidate that is a strict dark-set RBH (**Supplementary Table 2**), A0A1W0X1B3, also has a genome-wide reciprocal best hit and a computed dN, but in the balanced dN sample it was drawn into the conserved-dark-core group rather than the candidate group, so it is counted there and not among the nine candidate rows shown here; this accounts for the 10-versus-9 difference between the dark-set-membership tier and the candidate rows of the genome-wide dN pairs.

| ***H. exemplaris* ID** | ***R. varieornatus* RBH partner** | **dN** | **dS** | **Aln (codons)** |
|---|---|---|---|---|
| **A0A1W0WE38** | A0A1D1UF57 | 0.420 | sat. | 411 |
| **A0A1W0WL50** | A0A1D1W5B4 | 0.619 | sat. | 429 |
| **A0A1W0WRH0** | A0A1D1VGW9 | 0.240 | sat. | 473 |
| **A0A1W0WX74** | A0A1D1VI82 | 0.719 | sat. | 312 |
| **A0A1W0X1Q4** | A0A1D1V3F4 | 0.360 | sat. | 476 |
| **A0A1W0X7Y8** | A0A1D1VU58 | 0.716 | sat. | 272 |
| **A0A1W0XAS8** | A0A1D1VEA2 | 0.581 | sat. | 583 |
| **A0A1W0XAY2** | A0A1D1UWF1 | 0.453 | sat. | 591 |
| **A0A9X6RLR9** | A0A1D1V0I7 | 0.719 | sat. | 331 |

## Supplementary Notes

### Supplementary Note 1 | Robustness checks and limits of the analyses

#### Dark set definition

In UniProt release 2026_03, 15 of the 6,885 dark proteins (0.22%) carry an InterPro cross-reference and, with the corresponding changes in *R. varieornatus*, 9 of the 1,898 conserved dark-core proteins (0.47%) would leave the core, none of them among the 39 candidates. Less conservative definitions give larger dark sets in *H. exemplaris* (no Pfam domain, 8,483 proteins, 40.7%; no PANTHER family, 8,673, 41.6%; no SUPERFAMILY match, 9,659, 46.4%). Conversely, a dark protein can still match a member-database signature that InterPro has not integrated: in UniProt release 2026_03, 511 of the 6,885 dark proteins (7.4%) and 170 of the 1,898 conserved-dark-core proteins (9.0%) carry only such signatures, most of them (90%) from Gene3D, PANTHER, SUPERFAMILY or PROSITE.

#### Homology searches and coverage threshold

The homology searches of the main analysis used no alignment-coverage threshold. To test this choice, both searches were repeated with alignment coordinates, which returned almost the same hits as the stored searches (forward, 18,654 hit pairs, one of them different; reverse, 0.2% of 326,700 pairs different; no protein enters or leaves the conserved dark core, and one moves from the homolog to the reciprocal-best-hit tier). The 6,885 dark sequences were also searched in reverse orientation as decoys, which gave hits for 46 (0.67%). Requiring at least 50% query and target coverage gives a conserved dark core of 1,360 proteins (1,284 of them among the 1,898), including 34 of the 39 candidates and all five CAHS proteins, with 35% of them in the higher-disorder group, and lowers the decoy rate to 0.10% (7 sequences). Requiring E ≤ 10⁻⁵ instead gives 1,767 core proteins (38 of the 39 candidates). With the coverage threshold applied also to the *P. metropolitanus*, *H. henanensis* and *E. testudo* searches (query coverage only for the genomic *E. testudo* spans), 44.3% of the dark proteins have a homolog beyond *H. exemplaris*, against 65.4% without it (source table in the repository, data/m2h_threshold_partition.csv). In the translated *E. testudo* search, the reversed-sequence control gave hits for 14 of the 20,832 queries (0.07%). The expression tests were repeated on this coverage-defined core (879 lower-disorder and 481 higher-disorder proteins) without other changes. The higher-disorder group is still induced more often than the lower-disorder group under desiccation (21.6% versus 11.9% of bHd gene models, odds ratio 2.04, q = 0.018) and in the 500 Gy condition (23.2% versus 13.6%, odds ratio 1.91, q = 9.2×10⁻⁵), and not at the other doses, with the doses pooled or under bleomycin. The core remains over-represented among the genes induced in the 500 Gy condition (1.31×, two-sided p = 1.1×10⁻⁵) and by desiccation (1.56×, one-sided p = 8.3×10⁻⁵), and more weakly among those induced in the pooled irradiation contrast (1.19×, one-sided p = 0.012). The bleomycin enrichment (1.39×, one-sided p = 0.11) and the upward shift of the pooled log2 fold changes (two-sided Mann-Whitney p = 0.15) are not significant at this threshold. Of the 76 proteins that enter the core only at this threshold, 36 map to a bHd gene model by the search described in the Methods, so the desiccation tests use 702 mapped core proteins. In *R. varieornatus*, the early transient persists (2.3-fold at 4 h).

#### Mass-spectrometry detection

Two further tardigrade proteomics datasets were excluded because one searched a different gene-model set and the search database of the other could not be verified. The numbers of detected proteins given in the Results are counts over the full dark set, whereas the detection rates plotted in **Supplementary Figure 1b** are computed over the 6,789 dark proteins carrying at least one uniquely identifying tryptic peptide (408 and 225 of these at the one-peptide and two-peptide criteria; 266 and 166 of the 1,865 such core proteins). By conservation tier, detection at the one-peptide and two-peptide criteria falls from 17.1% and 11.4% of the 404 Tardigrada-tier proteins to 0.77% and 0.17% of the 2,348 proteins found only in *H. exemplaris* (**Supplementary Figure 1c**).

#### Pairwise divergence

Nine candidates are themselves strict reciprocal-best-hit (RBH) pairs; a tenth candidate with a genome-wide RBH, A0A1W0X1B3, had already been drawn into the conserved-dark-core sample and is counted there, and the other 29 candidates have no RBH partner and no dN value. Amino-acid identity and dN are not independent, so the difference between the conserved dark core and the annotated controls is a descriptive difference in pairwise dN under the stated pipeline, not evidence of a distinct evolutionary regime.

#### Disorder threshold

The distribution of the disordered fraction over the conserved dark core has one peak near 0 and a second at 1.0 (193 proteins predicted fully disordered). The cut at 0.5 is a convention rather than a natural minimum: a three-component mixture, with a narrow component for the fully disordered proteins, fits better still than the two-component mixture, and the kernel density estimate is lowest near 0.64. Within *H. exemplaris*, the dark set is more disordered than the annotated proteins in every length bin (**Supplementary Figure 1e**), so the difference is not a length artefact. In the comparison of ten ecdysozoan proteomes, *H. exemplaris* has 6,871 dark proteins (6,885 with the annotation of 2 July 2026), and its disorder values equal those of the main analysis for all 20,832 proteins. Repeated on one protein per gene (the gene-centric UniProt files), the comparison gives the same outcome.

#### Sequence-based predictors

For the signal-peptide and topology predictors, only the dark-versus-annotated contrast is claimed; absolute rates are not calibrated. The Q/N-rich and low-complexity labels are compositional predictions, not demonstrated mechanisms. As a calibration of the SHARK-Dive similarities, 8,000 randomly chosen pairs were rescored after shuffling each sequence (composition kept, order removed); their median similarity was 0.21, against 0.23 for the same pairs unshuffled.

#### Lipid-pocket motif screen

With 1,000 draws the decoy mean and SD are stable and z is reproducible. The five families that do not clear the null (CRABP2, PTGDS, AKR1C3, ACBP/DBI, FABP4) are reported for completeness (**Supplementary Table 1**). The two error-control levels differ: family recovery is Benjamini-Hochberg-controlled across the 27 motif-family maxima, whereas the per-protein candidate call is a fixed decoy-ceiling threshold (decoy mean + 3 SD) and is not itself FDR-controlled at the level of individual proteins. The decoy null is size-matched (identical residue count, drawn from the same reference structure) but is not matched for pocket compactness, residue burial, local topology or model confidence (pLDDT). A null matched on those properties, together with a blinded benchmark, would be required to convert these motif candidates into validated lipid candidates. We therefore report the 39 as candidate lipid-pocket-like-motif proteins.

#### Cross-species, cavity and co-fold tests

A one-directional best hit at low identity is not reliable evidence of orthology: for example, a single *P. metropolitanus* protein, XP_055338426.1, was the one-directional best hit of 12 candidates from 8 motif families, at 18 to 28% identity. RBH orthologs cluster at higher sequence identity (median 55.5%), so the restricted set of **Supplementary Figure 4c–e** cannot address whether the pocket signal persists below 30% identity. In the fpocket cavity search, the one candidate whose motif exceeds the random-residue control by two standard deviations is A0A9X6NC32 (GLTP motif; 0.91 of its motif residues line a cavity, against a mean of 0.51 for random residue sets of the same size, z = 2.7). In the co-fold test, the single negative control and single seed per pair are a limitation; multiple candidate-specific decoys and repeated seeds are left to follow-up work.

#### Function transfer

On the held-out set of 1,000 annotated proteins, precision was 63% at the confidence threshold of 0.30 and 76% at 0.40. The held-out split is not family-blocked, so close-homolog leakage may inflate this precision; it is reported as an upper bound.

#### Expression analyses

For the group-induction test under desiccation, the 14 gene models mapped by proteins of both groups were left out; assigning them all to the higher- or to the lower-disorder group gave q = 7.9×10⁻³ or 0.012. The overlaps of the desiccation-induced set with the radiation-induced and the bleomycin-induced sets do not differ from chance, which is a failure to reject, not evidence of independence. The radiation-desiccation overlap also depends on the mapping between bHd gene models and reference proteins: the test gives p = 0.055 when proteins sharing a bHd gene model are counted as one unit and p = 0.026 when only proteins with an unshared bHd gene model are counted. The candidates are not over-represented among induced genes; with limited power and an expression-floor confound this is a failure to detect enrichment, not evidence of a constitutive role.

## Notes

### Competing Interest Statement

The authors have declared no competing interest.

